# Imaging-coupled omics reveals immune-evasive states of spontaneously micronucleated cells in esophageal adenocarcinoma

**DOI:** 10.64898/2026.12.28.777241

**Authors:** Tsai-Ying Chen, Maryam Akbarzadeh, Li You, Maria Teresa Lopez-Cascales, Jasper Sanders, Junfeng Huang, Chris Georgas, Julia Myrda, Johanna van Vliet, Lulu Notschaele, Thomas Ederveen, Ting-Chun Chou, Swati Garg, Sarah Derks, Miao-Ping Chien

## Abstract

Chromosomal instability (CIN) is a hallmark of cancer, yet how tumor cells survive persistent chromosome mis-segregation and evade immune surveillance remains poorly understood. Micronuclei, a frequent consequence of CIN, provide a window into these processes, but the inability to prospectively isolate viable, spontaneously micronucleated (MN) cells has limited their molecular and functional characterization. Here, we developed and applied a machine-learning-assisted, imaging-guided photolabeling and single-cell omics platform to selectively isolate and profile spontaneous MN cells from patient-derived esophageal adenocarcinoma (EAC) organoids. Integrating single-cell transcriptomics with functional perturbation assays revealed that MN cells exhibit suppressed chromosome-maintenance programs, metabolic and biosynthetic quiescence, compensatory upregulation of glutamate receptors, and reduced antigen-presentation pathways. These findings prompted us to investigate how MN cells contribute to the paradoxical immune resistance of CIN-high cancers. To directly connect immune-interaction behaviors with molecular states, we established a technically challenging workflow integrating two hours of live-cell imaging of autologous tumor–CD8⁺ T-cell co-cultures, computational tracking and classification of tumor–immune interactions, and image-guided selective photolabeling and isolation of MN and non-MN tumor cells together with their interacting T cells for single-cell RNA sequencing. Long-term live-cell imaging demonstrated that MN cells were less susceptible to autologous CD8⁺ T-cell-mediated killing than non-MN cells. Molecular profiling of the interacting cell populations further revealed that MN-associated T cells acquired exhaustion-associated transcriptional features and upregulated myeloid-attracting cytokines, suggesting reciprocal tumor–immune dysfunction. Together, our findings identify spontaneous micronucleation as a marker of distinct tumor-cell states associated with immune evasion and establish a powerful approach for studying the dynamic tumor–immune interactions at molecular level.

**Significance:** In chromosomally unstable cancers such as esophageal adenocarcinoma, where responses to immune checkpoint blockade remain limited, the contribution of spontaneously micronucleated cells to tumor persistence and immune evasion remains poorly understood. Using imaging-guided photolabeling coupled with single-cell omics, we identified distinct molecular programs in naturally occurring MN cells, including upregulation of regulatory long non-coding RNAs associated with suppressed chromosome-maintenance pathways, metabolic and biosynthetic quiescence, and reduced antigen presentation. Importantly, by integrating live-cell tracking of autologous tumor–T-cell interactions with selective isolation and single-cell sequencing of interacting cell populations, we demonstrate that MN cells resist T-cell-mediated killing and are associated with dysfunctional T-cell states. These findings reveal how spontaneous MN cells may persist during ongoing chromosomal instability and contribute to immune evasion in EAC.

## Introduction

Cells with high proliferative potential, such as stem cells, embryonic cells, rapidly dividing somatic and cancer cells, are susceptible to aberrant mitoses(1–4). Errors in DNA replication, chromosome segregation and defects in their safeguarding machinery lead to genomic instability(5–7). Chromosomal instability (CIN) is a form of genomic instability characterized by persistent chromosome mis-segregation across successive cell divisions, and is associated with developmental disorders, rare diseases and cancer(8–12). Chromosome mis-segregation frequently generates micronuclei, small extranuclear bodies containing mis-segregated chromosomes, which have emerged as prominent biomarkers of ongoing CIN and are important intermediates in genome evolution, especially in cancer(13–15).

The current understanding of micronucleated (MN) cell biology has largely been derived from experimental systems in which chromosome segregation errors are induced through pharmacological or genetic perturbations of mitotic regulators(16–18). Recent integration of live-cell imaging with single-cell genomics has begun to reveal how chromosomal alterations generate spontaneously arising micronuclei in cell-line models(19). However, little is known about the endogenous molecular states of cells that spontaneously form and persist with micronuclei, particularly in human cancers with high chromosomal instability. Whether MN cells in these cancers resemble a transient state generated by acute genomic perturbations, or acquire distinct programs that enable continued survival in chronic CIN remains unresolved.

Molecular state of naturally occurring MN cells may also have important consequences for how CIN shapes interactions between genomically unstable cells and their environment. Despite the extensive genomic alterations associated with CIN, highly unstable cancers do not necessarily elicit effective anti-tumor immunity(20). Esophageal adenocarcinoma (EAC), a tumor type characterized by extensive CIN(21), frequently exhibits limited productive T-cell infiltration and a chronically inflamed, immunosuppressive microenvironment enriched in myeloid populations(16,22). Whether the endogenous state of spontaneous MN cells contributes to this apparent disconnect between genome instability and immune recognition remains largely unknown, in part because of the technical challenges in the isolation of naturally occurring MN cells.

Here, by combining imaging-guided selection of living spontaneous MN cells with unbiased single-cell transcriptomics, we defined the endogenous molecular state associated with spontaneous micronucleation in EAC patient-derived organoids. We identified coordinated changes in chromosome maintenance, regulatory non-coding RNAs, metabolism, translation and antigen presentation that distinguished persistent spontaneous MN cells from experimentally induced states. By further integrating autologous CD8 T-cell co-culture with long-term live-cell imaging and molecular profiling, we found evidence of how this MN-associated state shapes cell-cell interactions and immune recognition. Together, our study defines spontaneous micronucleation as a persistent cellular state linking continued chromosomal instability with stem-like survival programs and altered interactions with the cellular environment.

## Results

### Live-cell isolation of spontaneously occurring micronucleated cells in chromosomally unstable esophageal cancer

Micronuclei are widely recognized as morphological hallmarks of chromosome mis-segregation and genomic instability. However, whether spontaneously occurring micronucleated cells that naturally persist within human tumors represent transient damaged/dysfunctioning cells or a distinct adaptive cellular state remains unknown. To address this question, we studied patient-derived organoids (PDOs) established from EAC, a tumor type characterized by extensive chromosomal instability, complex structural variants, and frequent mutations in cell-cycle checkpoint genes(21).

To prospectively isolate naturally occurring micronucleated (MN) cells, we applied our machine learning-assisted, imaging-guided single-cell photolabeling platform(23) to 2D cultures of esophageal adenocarcinoma PDOs (Supplementary Fig. 1). A custom-built ultrawide field-of-view optical (UFO) microscope integrated with an autonomous image-analysis pipeline enabled high-throughput identification of individual MN cells, that were selectively photoactivated in the presence of a photoactivatable DNA dye (Methods; Fig. 1A; Supplementary Fig. S1A, Additional Data 1). Morphologically matched non-MN cells were photoactivated in parallel cultures as controls, and the cells were subjected to fluorescence-activated cell sorting (FACS) for downstream single-cell sequencing (Supplementary Fig. S1B; Additional Data 2). Across three independent EAC PDO lines (Table S1), spontaneous MN cells comprised approximately 2-10% of the tumor cell population (Fig. 1B).

**Fig. 1:**
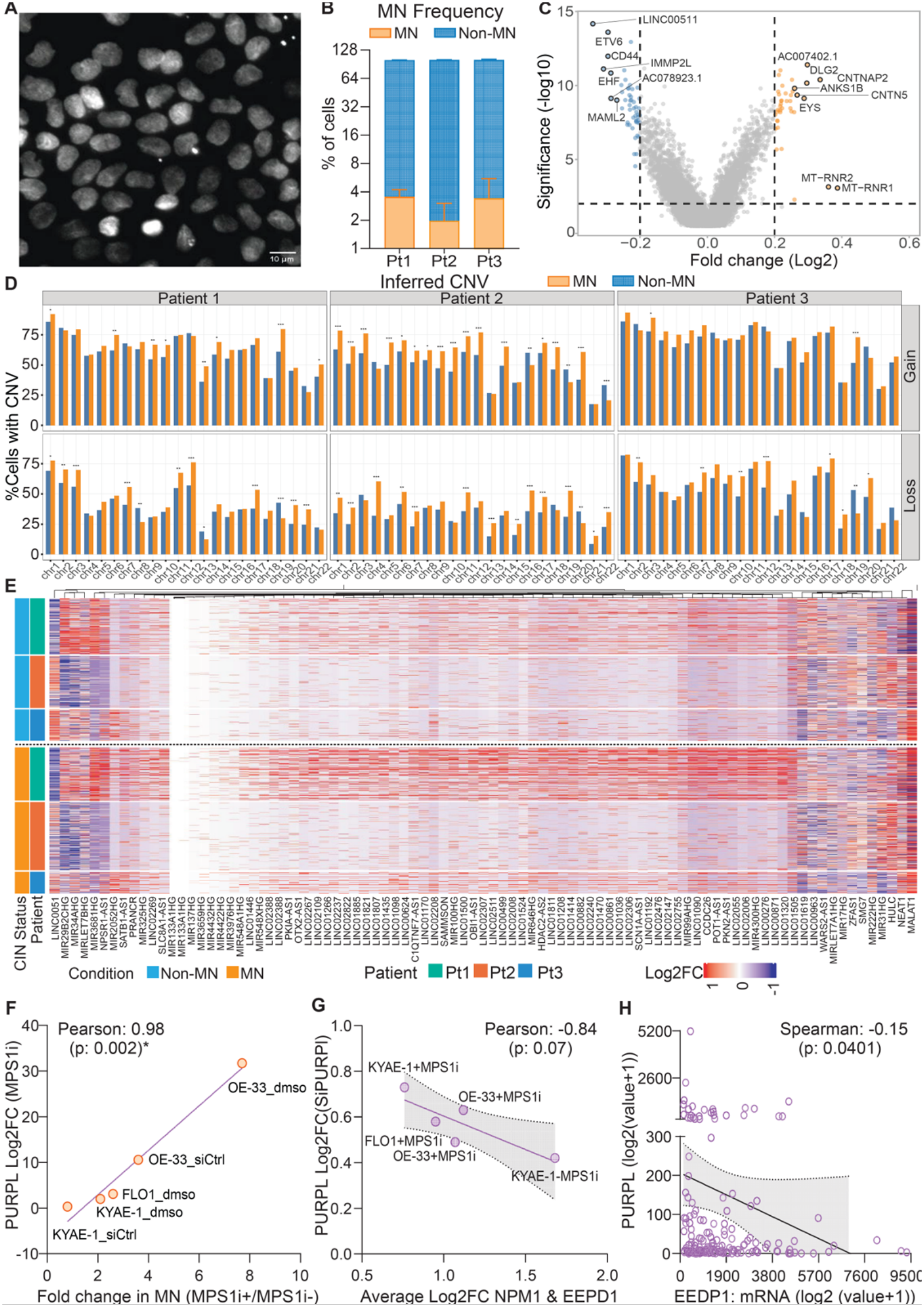
Transcriptional landscape of spontaneous MN is skewed to non-protein-coding genes: **A,** Image from one of the three patient-derived organoid cells labelled with the photoactivatable DNA dye, show spontaneously occurring micronuclei cells in the center and one o’ clock. **B,** Frequency of spontaneously occurring micronucleated cells in three patient-derived organoids averaged across a dozen of region of interest (ROI) per sample. **C,** Volcano plot showing the distribution of differentially expressed genes in MN (orange) and non-MN (blue) cells. **D**, Inferred copy number variation from single-cell sequencing for overall gain and loss per chromosome in matched MN and non-MN cells (Fisher’s exact test with Benjamini-Hochberg (BH) correction, * p<0.05, ** p<0.01, *** p<0.001). **E,** Expression heatmap of differentially expressed, long-non-coding RNA and microRNA (limma analysis scRNAseq, adj. P-value < 0.05); each row represents a single cell, and the expression of each gene per column is normalized to the mean expression across pooled control cells. **F,** Pearson correlation between the fold change in frequency of micronucleated cells (multiple ROIs using confocal microscopy) and expression of lncRNA-PURPL (RT-PCR) after forced CIN induction through monopolar spindle kinase-1inhibition [P 0.0024]. **G.** Scatter plot showing the relationship between the expression pattern of *PURPL* with *NPM1* and *EEPD1* after PUPRL knockdown in MPS1i treated or untreated EAC cell lines (each data point in f and g is the average of a minimum of two independent experiments performed in duplicate). **H.** Spearman correlation between lncRNA PURPL and EEPD1 expression in the TCGA-GDC-2025 dataset comprising 185 samples.

Shallow whole-genome sequencing confirmed that all three PDOs belonged to the CIN molecular subtype and harbored extensive structural rearrangements, including CDKN2A loss in all three, and TP53 loss in two of the three organoids (Supplementary Fig. S1C; Additional Data 3). These genomic alterations are characteristic of CIN-positive tumors and provide a biological setting in which spontaneous chromosome segregation errors and micronucleus formation can occur (16,19). We isolated 960 MN and an equal number of matched non-MN cells (n=1920 in total) from three independent patients for single-cell transcriptomic profiling, generating one of the largest datasets of viable spontaneously occurring micronucleated cells and their matched non-MN cells reported to date.

### Transcriptional state is governed by regulatory RNAs in MN cells

To obtain an unbiased view of the transcriptional programs associated with spontaneous micronucleus formation, isolated cells were subjected to VASA-seq(24), enabling simultaneous capture of coding and non-coding transcripts. Following quality control, 883 MN cells and 772 non-MN cells were retained for downstream analysis (Fig. 1C; Table S2). Because micronuclei originate from chromosome segregation errors, we first investigated whether spontaneous MN formation preferentially involves specific chromosomes. Inferred copy-number analysis showed that chromosomal losses were more prevalent than gains in MN cells than in the non-MN cells (Fig. 1D). Losses involving chromosomes 2, 7 and 17 in MN were consistently enriched across all three PDOs, whereas recurrent losses affecting chromosomes 1, 11, 12, and 20 were observed in two of the three patients. In contrast, chromosomal gains were uniformly associated with both MN and non-MN cells. In only two of the three PDOs, MN cells showed differential gains in chromosomes 1, 3, 6, and 19. Overall, the inferred CNV profiles revealed no chromosomal or genomic regions that were consistently associated with spontaneous MN formation across all patients.

Despite profound genomic alterations, conventional UMAP visualization failed to separate MN and non-MN cells into distinct transcriptional clusters (Additional Data 4), suggesting that spontaneous micronucleation does not generate an entirely new transcriptional identity. Instead, differential expression analysis revealed a coordinated but relatively subtle transcriptional shift. Downregulated genes outnumbered upregulated genes by nearly twofold (adjusted p < 0.0001, log2FC-/+0.1), indicating that spontaneous MN cells adopt an overall transcriptionally repressed state rather than activating widespread stress-associated transcription (Supplementary Fig. S1D). Consistent with this observation, the analysis of genes involved in the mitotic spindle checkpoint, DNA damage response, Fanconi anemia, and chromosome maintenance pathways revealed significant downregulation of approximately 5% of these genes in MN cells, whereas none were significantly upregulated (Supplementary Fig. S1E, Tables S3-6). Common gatekeepers of genome maintenance, such as *NPM1*, *PRKDC*, *FANCL*, *ANAPC5*, *XRCC5*, *ATR*, *ATM*, and *PARP1* were among the top downregulated genes in this list.

Remarkably, global transcriptional repression was accompanied by the selective enrichment of regulatory non-coding RNAs. To identify the differentially expressed non-coding transcripts, we used the transcript discovery method described for VASA-seq. Nearly half of the transcripts that were significantly upregulated in MN cells corresponded to long non-coding RNAs (lncRNAs), whereas only a small fraction of downregulated transcripts belonged to this category (Fig. 1E). This analysis identified several upregulated lncRNAs in MN cells, including LINC01021 or PURPL (P53 Upregulated Regulator of P53 Levels, ENSG00000250337), an oncogenic lncRNA previously implicated in gastric cancer (25) (Additional Data 5). Similar to the structural variants, the differentially expressed ncRNAs were not preferentially associated with any specific chromosome or genomic region (Additional Data 6).

Because *PURPL* has been previously implicated in p53 regulation and malignancies (25,26), we investigated whether its induction was linked to micronucleus formation. To investigate this possibility, chromosome segregation errors were experimentally increased in three EAC cell lines (KYAE-1, FLO1, and OE-33) using an inhibitor of monopolar spindle kinase-1 (MPS1i). Across multiple independent experiments, *PURPL* expression increased proportionally with micronucleus frequency, suggesting a close association between persistent chromosome mis segregation and *PURPL* induction (Fig. 1F; Supplementary Fig.S1F-S1G). Next, we investigated whether *PURPL* contributes to the suppression of chromosome maintenance programs observed in spontaneous MN cells. Simultaneous MPS1 inhibition and *PURPL* knockdown showed reciprocal regulation between *PURPL* and the chromosome maintenance genes *NPM1* (nucleophosmin-1) and *EEPD1* (endonuclease/exonuclease/phosphatase family domain containing 1), with *PURPL* depletion restoring the expression of both genes (Fig. 1G). An inverse correlation between *PURPL* expression and *NPM1* and *EEPD1* was also observed in the publicly available EAC cohort (TCGA-GDC; n = 185) through the cBioPortal(27) (Fig. 1H).

Collectively, these findings suggest that spontaneously occurring micronucleated cells do not merely represent transient products of chromosome mis-segregation but instead adopt a coordinated adaptive transcriptional program characterized by global repression of chromosome maintenance pathways together with selective activation of regulatory non-coding RNAs. The identification of *PURPL* as a candidate regulator linking persistent micronucleation to suppression of genome maintenance further suggests that this adaptive state may actively reinforce ongoing chromosomal instability rather than simply arise as a consequence.

### Metabolic and biosynthetic quiescence but glutamate reliance of MN cells in EAC

Given that spontaneously occurring MN cells preferentially generate MN progeny across successive cell divisions(19), and having established that these cells represent a persistent cellular state, we next asked how they sustain despite ongoing genomic instability. Ontology analysis of the differentially expressed genes revealed widespread suppression of biosynthetic and central metabolic pathways, including glycolysis, fatty acid metabolism and oxidative respiration (Fig. 2A, Supplementary Fig. S2A, Additional Data 7, Tables S7-S9). In contrast, genes associated with glutamatergic signaling were significantly enriched (Fig. 2B), suggesting that spontaneous MN cells do not undergo metabolic collapse, but instead actively remodel energy consumption and production.

**Fig 2.**
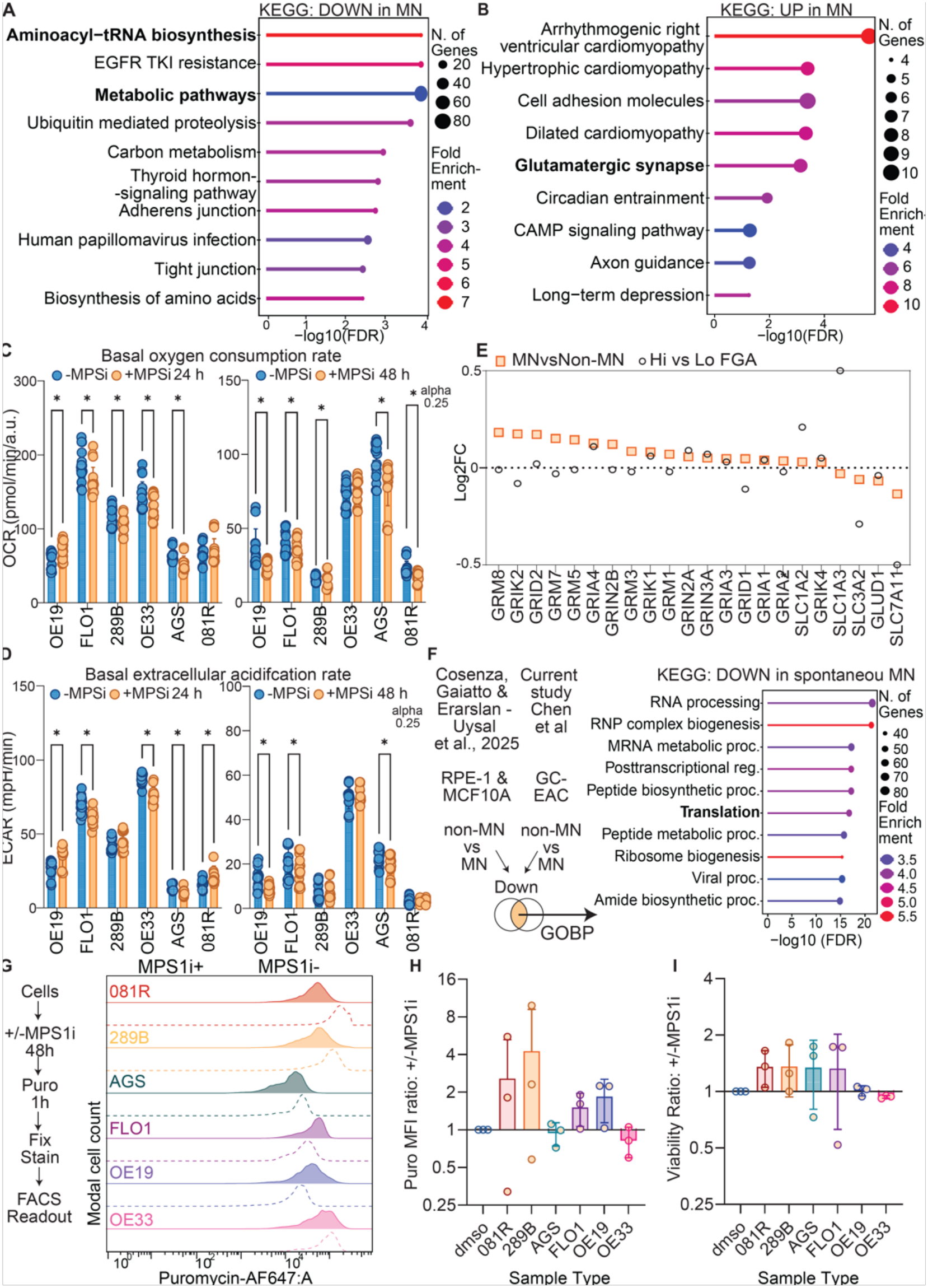
Suppression of metabolic and biosynthetic programs in MN cells. **A,** Gene ontology enrichment of significantly downregulated genes in MN cells compared with non-MN cells integrated from the scRNA-seq data of three patient-derived organoids showing metabolic pathways. **B,** KEGG enrichment of up regulated genes in MN compared to non-MN, showing upregulation of glutamate receptors and cGAS signaling pathways in MN cells. **C,** Reduction in basal oxygen consumption rate (oxidative phosphorylation + glycolysis) after 24h (left) or 48h (right) of treatment with MPS1 inhibitor in 4 and 5 out of 6 samples. **D,** Basal extracellular acidification rate (glycolysis) in six samples after 24 or 48h of MPS1 inhibitor treatment (multiple unpaired t-test, *<0.25).Bars are averaged from six replicates measured at three time points. **E,** Scatter plot showing the relative expression pattern of glutamate receptor and ion channel genes when compared between MN and non-MN cells (orange blocks), or EAC samples with a high (n=174) versus low (n=11) fraction of altered genome (FGA cutoff 0.05) from TCGA-GDC-2025 dataset (black circles). * GRIA2 has been reported to be involved in peritoneal metastasis of gastric cancer. **F**, Comparison of our data with a study reporting differential gene expression in spontaneous MN and non-MN cells (left). GO BP enrichment of common downregulated genes between EAC-MN and either of the two cell lines used in the reference dataset show translation and biosynthetic processes to be suppressed in spontaneously occurring MN cells (right). **G,** Histogram overlay of the fluorescence intensity of anti-puromycin antibody staining after 1h of puromycin labeling in EAC samples with or without induced CIN using 24h of treatment with MPS1 inhibitor. **H**, Paired dot plot showing the mean fluorescence intensity of anti-puromycin antibody after 1h of puromycin pulse, and **I,** viability, in EAC samples treated for 72h with MPS1 inhibitor.

To understand how much of the suppressed metabolic and biosynthetic signature scaled with the real world scenario, we analyzed six publicly available EAC cohorts comprising 341 molecularly annotated samples using cBioPortal(21,28–32) and used the fraction of genome altered (FGA) as a proxy for chromosomal instability. Differential gene expression analysis on 184 EAC samples from the TCGA-GDC cohort, stratified into low- and high-FGA groups, showed that approximately half of the metabolic genes downregulated in MN cells were also altered in EAC patients, with a fourth of those showing further suppression in high-FGA tumors (Supplementary Fig. S2B, C). Similar to the metabolic pathways, ribosome and translation related genes were also downregulated in the high-FGA samples (Supplementary Fig. S2D), suggesting an association between increased genomic instability and metabolically and biosynthetically quiescent cellular state.

Consistent with this transcriptional state, Seahorse metabolic flux analysis across four EAC cell lines and two patient-derived organoids demonstrated a reduced basal oxygen consumption rate (OCR), a readout of oxidative phosphorylation, following induction of micronucleation formation using MPS1 inhibition. Glycolysis, measured by the extracellular acidification rate (ECAR), was also reduced in five of the six models following MPS1 inhibition (Fig. 2C-D), indicating a broad suppression of central metabolic activity accompanied by experimentally increased CIN. The seahorse assay in the presence of electron transport chain inhibitor metformin revealed a basal dependence on oxidative phosphorylation in EAC PDOs (Supplementary Fig. S2E shows one representative).

Against this background of broad metabolic suppression, glutamatergic signaling showed the opposite pattern. Among the 28 genes encoding glutamate receptor subunits, 18 were differentially expressed, of which 14 were significantly upregulated in MN cells, whereas the intracellular glutamate clearance-associated transporter gene *SLC7A11* was markedly downregulated (Additional Data 8 Table S10). Several key components of this pathway, including *GRIA1-4*, *GRIK1*, *SLC7A11*, and *GLUD1*, displayed remarkably similar expression patterns in spontaneous MN cells and high-FGA EAC tumors (Fig. 2E), suggesting that glutamate-associated metabolic remodeling is accompanied by progressive chromosomal instability in vivo. To determine if the concurrent suppression of metabolic genes and enrichment of glutamate import receptors reflected the metabolic plasticity of MN cells, we quantified the expression of glycolysis and glutamate receptor-associated genes in three cell lines following induction of CIN with MPS1 inhibition in the presence of metformin (complex I inhibitor), the glutamate receptor antagonist DL-AP4, or excess glutamate. In two of the three EAC cell lines, increased CIN was accompanied by reduced expression of glycolytic genes and increased expression of glutamate receptor genes. Pharmacological inhibition of glutamate signaling further increased glutamate receptor expression, whereas excess glutamate partially reversed this response (Table S11, Additional Data 9A), supporting compensatory regulation of glutamatergic signaling during metabolic stress associated with CIN.

Since altered lipid metabolism has recently emerged as a metabolic vulnerability in gastric and gastroesophageal cancers(33), we further compared the lipid metabolic pathways between spontaneous MN cells and high-FGA tumors. Although individual lipid metabolic genes displayed heterogeneous regulation, genes involved in cholesterol biosynthesis, including *LSS* and *SCAP*, were consistently downregulated in both the datasets (Supplementary Fig. S2F), suggesting selective remodeling of lipid biosynthetic alongside broader metabolic quiescence during persistent CIN.

To determine whether reduced metabolism and translation represent a conserved feature of MN cells or is specific to EAC PDOs, we compared our dataset with published transcriptomic analyses of micronucleation induction by transient MPS1 inhibition in lung cancer(17) and spontaneously occurring MN cells in chromosomally unstable RPE-1 and MCF10A models(19). Genes related to protein translation and amino acid biosynthesis were consistently downregulated in MN cells across the experimental systems, whereas metabolic suppression was more prominent in MN cells derived from cancer models (Fig. 2F, Supplementary Fig. S2G). These comparisons identify translational suppression as a conserved feature of the MN state, whereas broader metabolic quiescence appears to be context-dependent.

To determine whether the transcriptional repression of protein synthesis could be recapitulated in vitro, we quantified puromycin uptake after MPS1 inhibition in EAC cell lines as a measure of nascent protein synthesis. While the cell viability remained largely unchanged after 48 or 72h of MPS1inhibition, puromycin incorporation tended to increase, especially after 72h (Fig. 2G-I, Additional Data 9B). Notably, genes encoding aminoacyl-tRNA synthetases (ARS) constituted the most prominently downregulated class of translation-associated genes in spontaneous MN cells and across the MN datasets examined (Supplementary Fig. S2H-J, Table S12). Because puromycin is an aminoacyl-tRNA analogue(34), increased puromycin incorporation under these conditions may not indicate enhanced translation, but could instead reflect depletion of charged tRNA pools; as shown by previous studies where a reduced availability of charged tRNAs enhanced puromycin activity(35). In the TCGA-GDC-2025 cohort, ARS expression exhibited a bimodal distribution across 185 EAC samples, and stratification according to ARS expression revealed a trend towards improved overall survival with higher ARS expression, implicating a reduced translational capacity to be associated with poor disease outcome (Additional Data 10).

With the concurrent transcriptional repression of genes associated with E3 ubiquitin ligases and translation, a cellular state of proteostasis is expected. Among the 666 annotated E3 ubiquitin ligases and associated factors(36), approximately 12% were significantly downregulated in MN cells. In contrast, genes involved in proteasome assembly were largely unchanged, with only PSMA3 downregulated and MIR100HG upregulated, relative to non-MN cells. Biochemical protein estimation after MPS1i treatment of EAC cell lines showed a lower protein content in four of the six samples (Supplementary Fig. S2K), supporting the notion of an overall failure of proteostasis in CIN(18).

Together, these findings identify metabolic and biosynthetic quiescence as prominent features of persistent MN. Translational suppression is conserved across spontaneous and experimentally induced MN models, whereas broader metabolic repression is particularly evident in cancer-derived MN cells (Additional Data 11). Against this globally quiescent background, selective enrichment of glutamate receptor programs suggests that MN cells retain specific metabolic and signaling routes that may support persistence under chronic CIN. Given the interactions of EAC cells with enteric neurons and cancer-associated fibroblast(33,37), glutamatergic signaling may provide a route through which metabolically quiescent MN cells respond to microenvironmental cues; however, establishing a direct dependence on extracellular glutamate requires further functional evidence.

### Immune-evasive adaptation in spontaneously occurring MN cells through suppression of antigen presentation and IFN signaling

A longstanding paradox in chromosomal instability biology is that persistent chromosome mis-segregation is predicted to stimulate anti-tumor immunity through activation of cytosolic DNA sensing, neoantigen display, and interferon signaling, yet highly CIN-positive tumors, such as EAC, remain remarkably resistant to immune surveillance(20). After establishing the metabolic and biosynthetic adaptations, we next investigated whether MN cells also undergo intrinsic remodeling of immune recognition pathways that could facilitate their persistence over immune clearance.

Interrogation of the Reactome pathways associated with interferon signaling and major histocompatibility complex class I (MHC-I) antigen presentation (Tables S13-14) revealed coordinated suppression of multiple components in spontaneous MN cells compared to their non-MN counterparts (Fig. 3A). Among the most significantly downregulated genes were *MAVS*, *UBE2N, CUL3*, *TAPBP*, and *B2M*, representing key regulators of cytosolic nucleic acid sensing, ubiquitination, antigen processing, and peptide loading. Rather than affecting isolated immune regulators, spontaneous MN cells exhibited coordinated attenuation across multiple steps required for effective antigen presentation.

**Fig. 3.**
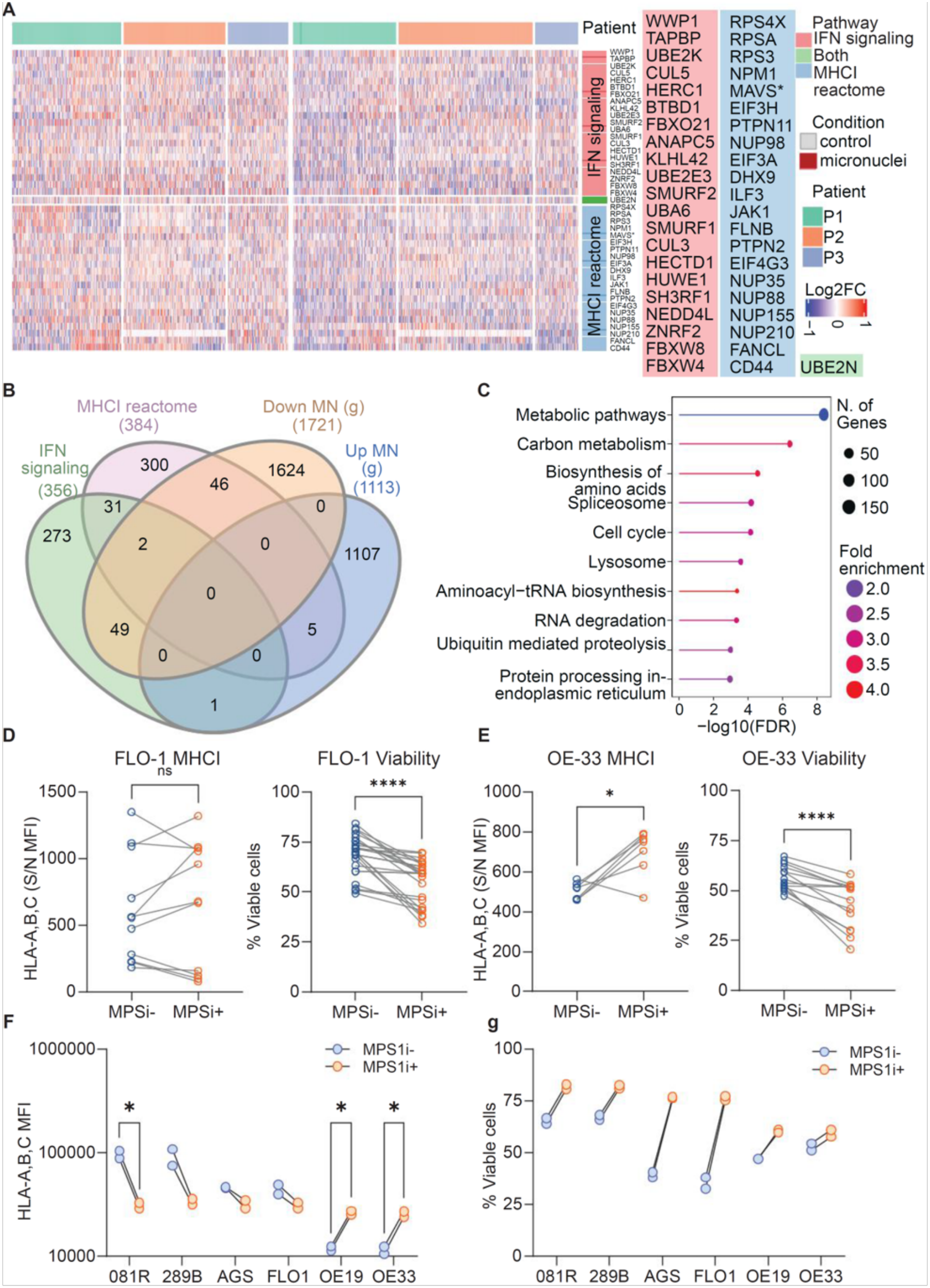
Antigen presentation and interferon signaling are specifically downregulated in spontaneous MN cells. **A,** Expression heatmap of genes associated with interferon signaling and MHCI reactome in MN and non-MN cells, whereas each column represents single-cell expression per gene (row) normalized to mean expression in pooled control (gray) cells. \**MAVS* expression is reported to be essential for RNA-sensing-mediated anti-tumor immunity in induced CIN models. **B**, Overlay of differentially expressed genes in MN with (padj <0.01, Log2FC 0.05) genes in reactome IFN signaling and MHCI (Table S 13-14), showing several downregulated genes in MN belonging to these pathways. **C,** Lollipop plot showing gene ontology enrichment against biological processes database for downregulated genes in MN cells show antigen processing associated terms. **D,** Paired dot plot showing MHC-I expression and viability of FLO1, and **e**, OE-33 cell line after MPS1 inhibition (paired t-test, *p<0.05), **p<0.005, ***p<0.0005, ****p<0.00005).

To determine whether this immune remodeling extended beyond canonical interferon signaling, Gene Ontology analysis using a broader set of differentially expressed genes identified significant suppression of pathways involved in protein processing in the endoplasmic reticulum, which is an essential component of MHC-I maturation, peptide loading, and antigen presentation (Fig. 3B,C).

Previous studies have shown that acute CIN induced by MPS1 inhibition activates MHC-I expression and anti-tumor immunity through cytosolic RNA sensing in lung cancer models(17). In contrast, spontaneous MN cells exhibited coordinated downregulation of interferon signaling and antigen presentation pathways, prompting us to compare the transcriptional programs between spontaneous and experimentally induced MN states. Across published spontaneous and MPS1i-induced MN datasets, most transcriptional changes were conserved, with genes downregulated in EAC-MN being cells similarly reduced in both spontaneous and induced MN models. However, several pathways were unique to spontaneous EAC-MN cells (Supplementary Fig. S3A,B). In particular, glycolysis- and protein secretion-associated genes were selectively downregulated in EAC-MN but remained elevated in spontaneous MN in RPE-1 and MCF-10A cells (Supplementary Fig. S3C). Most strikingly, genes suppressed in spontaneous EAC-MN cells, but induced following MPS1 inhibition were significantly enriched for interferon-gamma response and inflammatory response hallmark gene sets (Supplementary Fig. S3D), indicating fundamentally distinct immune programs between chronic spontaneous and acute induced CIN, likely due to nucleic acid sensing through micronucleus rupture in acute settings. Previous studies have reported the activation of inflammatory pathways following MPS1 inhibition in EAC cell lines(16). To determine whether this was accompanied by changes in antigen presentation, we quantified surface MHC-I expression following treatment with 0.5 μM MPS1 inhibitor for 72 h. Consistent with activation of inflammatory signaling, MPS1 inhibition significantly increased surface MHC-I expression in OE19 and OE33 cells, whereas FLO1 and patient derived 081R cells showed slight reduction or no change despite comparable reductions in cell viability (Fig. 3D-G).

Together, these findings indicate that transcriptional programs governing interferon signaling and antigen presentation diverge between spontaneous and experimentally induced MN states. While spontaneous MN cells suppress these pathways, acute CIN induced by MPS1 inhibition activates MHC-I expression, consistent with the previously described MAVS- and dsRNA-dependent inflammatory response associated with ruptured micronuclei (38).

### Reciprocal manipulations reinforce immune evasion after direct interaction with tumor infiltrating CD8+ T cells

Having identified the intrinsic coordinated suppression of antigen presentation and interferon signaling in spontaneous MN cells across three independent patient-derived organoids, we next sought to understand its functional consequences. Specifically, we investigated transcriptional changes after reciprocal interactions between tumor cells and CD8+ tumor-infiltrating lymphocytes (TIL). To this end, isolated, expanded, and surface labelled CD8+ TILs from freshly dissociated cancers were co-cultured with tumor cells from the same cancers (effector to target ratio 2:1). Our imaging-guided, prospective cell isolation platform (Methods) enabled simultaneous live-cell visualization of tumor-immune interactions and molecular profiling of interacting cells at the single-cell level. During the first two hours of co-culture, interacting pairs of MN cells and CD8+T cells (MN-T), and interacting non-MN cells and CD8+ T cells (non-MN-T) were prospectively identified, photoactivated, FACS sorted, and subjected to single-cell RNA sequencing (Fig. 4A,B; Supplementary Fig. S4A-B, Additional Data 12).

**Fig. 4.**
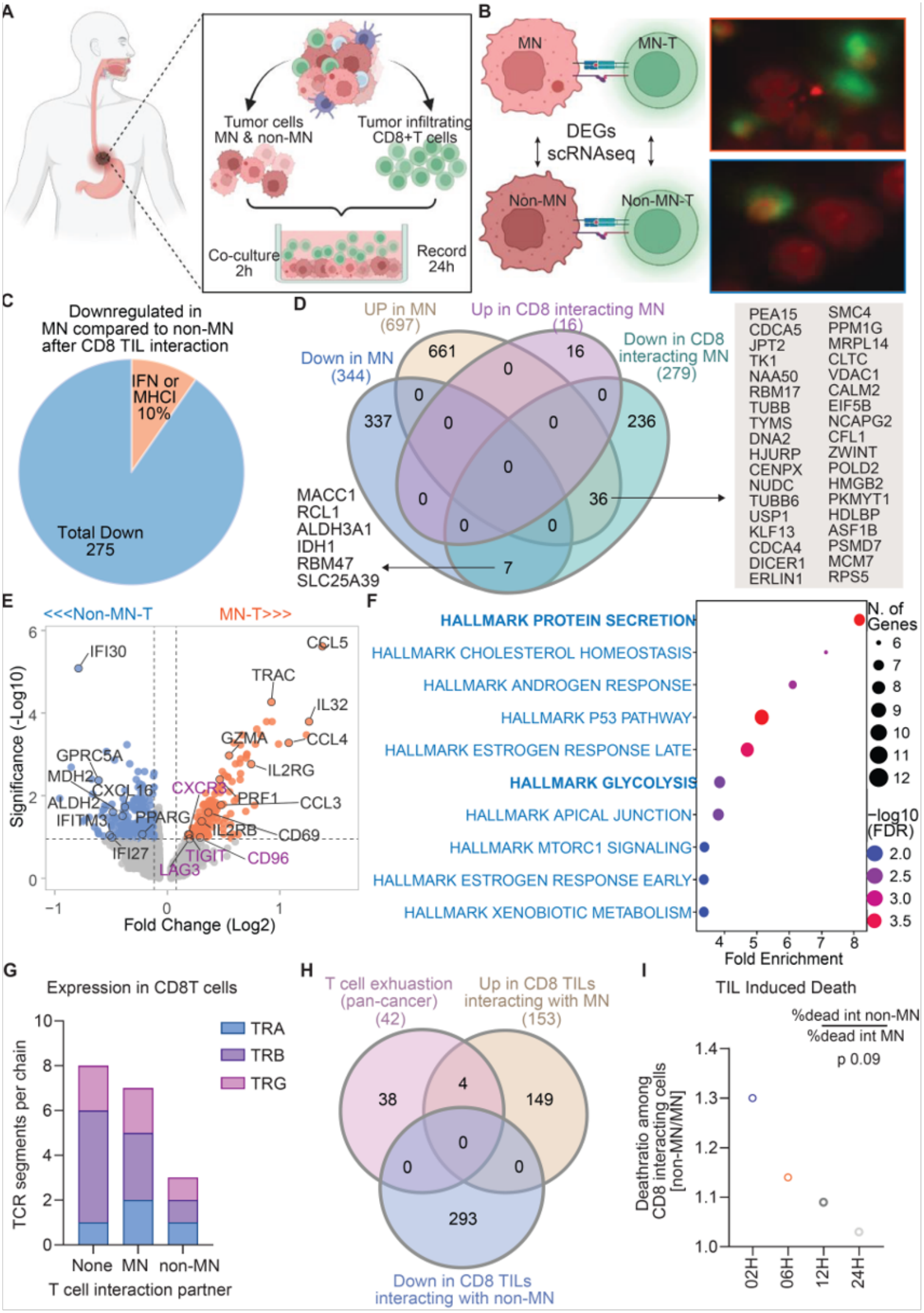
Reciprocal manipulations of MN and autologous-CD8 TILs in co-culture: **A,** Schematic representation of EAC tumors and autologous CD8+ tumor-infiltrating cell co-culture. **B,** Four cell populations (two interacting pairs) were prospectively isolated and subjected to scRNA-seq, differential gene expression analysis was performed between CD8 T cells interacting with MN and non-MN cells and between their respective MN-T and non-MN-T. **C,** Pie distribution showing 10% of total downregulated genes in MN compared to non-MN after T cell interaction belonging to IFN or MHCI pathways (5% of total downregulated in mono culture MN compared to non-MN-Fig.4b). **D**, Overlay of differentially expressed genes between MN and non-MN cells at monoculture with up-or down-regulated genes in MN compared to non-MN in immune co-culture after T cell engagement for the same patient-derived organoid cells. **E,** Volcano plot showing differential gene expression analysis in MN-T and non-MN-T cells; genes marked in violet are known T-cell exhaustion markers. **F,** Hallmark MsigDB shows enrichment of glycolysis- and protein secretion-related terms in downregulated genes in MN-T compared to non-MN-T. **G,** Number of sequenced TCR segment genes per chain in tumor infiltrating CD8 T cells present in monoculture or photo-labelled and sequenced after engagement with MN or non-MN cells in the co-culture. **H,** Overlay of the T-cell exhaustion marker (TEX signature) with differentially upregulated genes in CD8 TILs interacting with MN cells compared to CD8 TILs interacting with non-MN cells. **I**, Ratio of cell death in non-MN and MN cells interacting with CD8 TILs, as observed in long-term recording of tumor-CD8 TIL co-cultures (p 0.09, paired t-test, two-tailed).

To determine whether T cell engagement altered the transcriptional state of spontaneous MN cells differently than that of non-MN cells, we compared MN and non-MN cells after CD8+ T cell engagement (Supplementary Fig. S4C). Direct interaction with autologous CD8+ T cells failed to restore antigen presentation in MN cells. Instead, genes associated with interferon signaling and MHC-I antigen presentation remained coordinately suppressed in MN cells compared to non-MN cells, even after T-cell contact (Fig. 4C). Approximately 10% of the downregulated genes in MN cells compared to non-MN after CD8+ T cell engagement belonged to interferon signaling or antigen presentation pathways, including multiple interferon-inducible genes, ubiquitination components, and *TAP1*, indicating persistent impairment of antigen processing despite direct immune recognition (Fig. 4C).

Comparison of baseline MN cells with T-cell-engaged MN cells further revealed that immune interaction did not reverse the intrinsic MN state, but instead reinforced immune evasive adaptations. Genes involved in DNA replication (*POLD2, DNA2, TK1*), ion homeostasis (*CALM1, VDAC1*), and RNA processing (*RBM17, DICER1*) that were already altered in spontaneous MN cells compared to non-MN in monocultures were further suppressed following T-cell engagement (Fig. 4D). Hallmark pathway analysis demonstrated further suppression of interferon-α and interferon-γ responses after immune interactions (Supplementary Fig. S4D), suggesting that cytotoxic lymphocyte recognition was insufficient to overcome the adaptive immune-evasive program established in spontaneous MN cells.

To determine whether interactions with spontaneous MN cells reciprocally alter CD8+ T cell states, we compared the transcriptional profiles of CD8+ TILs that engaged MN or non-MN tumor cells. Differential gene expression analysis revealed upregulation of several T cell activation genes including *LCK, GZMA, PRF1* and *CD69* in MN-T with concomitant upregulation of *TIGIT, LAG3, CD96* and *CXCR3*—known T cell exhaustion markers. CD8+ TILs interacting with MN cells also upregulated genes for myeloid attracting chemokines, such as *CCL3*, *CCL4*, and *CCL5* and pro-inflammatory cytokine *IL32*(Fig. 4E). Hallmark pathway analysis of downregulated genes revealed reduced protein secretion, cholesterol metabolism, and glycolysis in MN-interacting CD8+ TILs (MN-T) compared to CD8+ TILs interacting with non-MN cells (non-MN-T) (Fig. 4F). Despite the increased expression of several T-cell activation genes ImmuneSigDB analysis demonstrated the enrichment of naïve-like CD8 T cell signatures in MN-T cells (Supplementary Fig. S4E), suggesting an incompletely activated, exhausted, or dysfunctional T cell state.

To further investigate cancer cell-induced T cell activation, we profiled monocultured CD8+ TILs in parallel with MN-T and non-MN-T cells and analyzed the T-cell receptor (TCR) transcripts. Fruitful TCR engagement with the MHCI-antigen-peptide complex results in rapid clonal expansion, reducing clonal diversity, and restricting the types of TCR chains expressed. This analysis revealed evidence of clonal expansion in non-MN-T cells, whereas MN-T cells closely resembled monocultured CD8+ TILs (Fig. 4G, Table S18), indicating impaired antigen-driven T cell activation after MN cell engagement. Upregulation of several exhaustion markers (39), (Fig. 4H), alongside the activation-associated genes in MN-T, suggests that while the reinforced proximity with tumor cells could activate the autologous tumor-infiltrating CD8+ T cells in co-cultures, the sub-optimal antigen presentation on MN cells likely enforces early exhaustion.

In parallel with the short-term co-culture for isolation and molecular profiling of interacting tumor and CD8+T cell pairs, 24-hour live-cell imaging was performed to quantify T cell behavior and tumor cell fate. Notably, during the initial stages of co-culture, CD8+ T cells established contact with spontaneous MN cells more frequently than non-MN cells (Table S15). However, despite the increased interaction frequency, MN cells remained significantly less susceptible to T-cell-mediated death than non-MN cells (Fig. 4I). Thus, physical recognition alone was insufficient to eliminate spontaneous MN cells, indicating that these cells remained functionally resistant to immune-mediated killing, even after a direct physical interaction.

Together, these findings demonstrate that spontaneous MN cells establish an immune-evasive state characterized by impaired antigen presentation and attenuated interferon signaling. CD8+ TILs that engage with MN cells exhibit reduced glycolytic activity(40), limited clonal expansion, and increased expression of myeloid chemokines and inhibitory receptors, including TIGIT, consistent with impaired anti-tumor activation(41).

## Discussion

Chromosomal instability has long been regarded as a double-edged sword in cancer, simultaneously promoting tumor evolution while stimulating anti-tumor immunity through micronucleus formation and activation of innate immune signaling(42). Much of what is known about micronuclei cells has been established using experimentally induced chromosome segregation errors, leaving unresolved whether spontaneously arising micronucleated cells that persist during tumor evolution behave similarly to the experimental settings. By prospectively isolating living spontaneous MN cells directly from patient-derived organoids before molecular profiling, our study revealed that these cells represent a fundamentally different biological state from the acute inflammatory MN cells described in induced CIN models. Studying this biological state is essential to advance our understanding of the disease level heterogeneity in tumor evolution, where assessing the mere amount of CIN does not assist with prognostication(43).

The association of non-coding regulatory RNA with programs driving chromosomal instability in CIN is one of the most important findings of this study. CIN-associated induction of double-stranded RNA-mediated anti-tumor immunity(17), and MN formation in reduced availability of gatekeepers of genomic stability, such as nucleophosmin1 (*NPM1*)(44) and endonuclease/exonuclease/phosphatase family domain containing 1 (*EEPD1*)(45) has long been implicated. While reports of non-coding RNAs in regulation of the genomic stability exist(46,47), this is the first report of a network involving non-coding RNA, chromosomal instability, and micronucleation; where within a transcriptionally repressive state of MN cells, a massive increase of regulatory RNA expression correlates with suppression of *NPM1* and *EEPD1* expression, further fueling the CIN phenotype.

We and others have shown that spontaneous MN cells emerge as persistent adaptive intermediates that survive chronic chromosomal instability rather than representing transient by-products of mitotic failure destined for immune clearance. In paired comparisons with their non-MN counterparts, it appears that MN cells provide a functionally advantageous state through coordinated system-level remodeling. MN cells broadly suppress oxidative metabolism, glycolysis, translation, and protein turnover while selectively increasing glutamate receptors. Such coordinated remodeling is consistent with a low-energy survival strategy that minimizes biosynthetic burden while preserving essential cellular functions during chronic genomic stress. Similar stress-adaptive programs have been described in quiescent and therapy-resistant stem-like cells. Metabolic targeting of tumors is a widely discussed topic where metabolic plasticity and bidirectional crosstalk with tumor resident cells is an established feature of therapy-resistant, metastatic, and relapse-inducing cancer stem cells(48). In vivo vulnerability to lipid metabolism in gastric cancers, a related CIN model, was altered in the presence of enteric neuros(33), some of which are known to provide glutamate substrates to support cancer stem cells(48). Blocking GRM4, a glutamate receptor in murine tumor models, enhances anti-tumor immunity and reduced tumor growth(49).

Spontaneously occurring micronucleated cells in CIN models can give rise to both MN and non-MN cells in successive cycles. A higher self-renewal capacity was observed in spontaneously occurring MN cells using live cell imaging through successive mitoses(19). Considering the previously identified slow cycling and transcriptionally altered quiescent metabolic features, MN cells seem to share some stem-like-features(50). These findings suggest that spontaneous micronucleation is not merely a morphological consequence of chromosome mis-segregation but instead represents an adaptive cellular state that enables continued survival under persistent genomic stress.

Our data show that MN cells use one of the most common tactics of immune evasion by cancer, the downregulation of the class I MHC - antigen expression pathway. Our study demonstrates that this adaptive state has direct functional consequences for tumor-immune interactions. Although CD8+ tumor-infiltrating lymphocytes efficiently recognize and physically contact spontaneous MN cells, these interactions are inefficient for eliminating micronucleated tumor cells. MN cells simultaneously suppress intrinsic interferon signaling and antigen presentation while inducing reciprocal changes in interacting CD8+ T cells, including reduced glycolytic activity, impaired clonal expansion, and increased expression of inhibitory receptors. Upregulation of a known microRNA sponge and regulator of T cell differentiation, MALAT1(51) in CD8+ T cells interacting with MN cells is an intriguing observation. While evidence of intercellular transfer of genomic DNA in CIN exist(52), whether MN cells can transfer some of the regulatory RNA to interacting T cells remains a topic for future investigation.

In addition to understanding the altered global programs in tumor-infiltrating CD8+T cells, our data also showed significant upregulation of TIGIT in CD8+T cells interacting with MN. While most immune checkpoint blockade (ICB) treatments focus on PD1, a co-blockade of PD1 and TIGIT could result in better outcomes(41). Initial results from the phase II EDGE-Gastric study suggest that dual blockade of TIGIT (domvanalimab) and PD-1 (zimberelimab), combined with chemotherapy as the first-line treatment, demonstrates encouraging clinical activity(53), while results from ongoing phase III trials are awaited. Whether this strategy will provide meaningful benefit for patients with chromosomal instability (CIN) esophageal adenocarcinoma (EAC), a subgroup that generally derives limited benefits from anti-PD-1 therapy, remains to be determined.

Our data suggest that spontaneous MN cells evade immune surveillance by limiting their immunogenicity and actively reshaping the responding immune compartment into a dysfunctional state. Such reciprocal adaptation provides a cellular mechanism through which CIN-positive tumors can sustain prolonged interactions with cytotoxic lymphocytes, while escaping immune elimination. Another mechanism of immune evasion is the recruitment of immunosuppressive myeloid cell populations, which frequently dominate the tumor microenvironment of esophageal adenocarcinoma(22). In our co-culture experiments, autologous CD8+ T cells that interacted with MN cells upregulated myeloid attracting chemokines (CCL3-5)compared to CD8+ T cells that interacted with non-MN cells. The contribution of CIN-driven secretion of myeloid attractant CXCL18 to the immunosuppressive microenvironment s a topic of active investigations(16).

In conclusion, our work redefines spontaneously occurring micronucleated cells from the passive consequences of chromosome segregation errors into persistent adaptive intermediates that actively sustain chromosomal instability while escaping immune elimination (Fig. 5). We propose that this adaptive MN state represents a previously unrecognized mechanism through which CIN-positive tumors reconcile continuous chromosome mis-segregation with long-term survival and immune resistance. Together with our findings, we established a basis linking chromosome mis-segregation, adaptive cellular reprogramming, and immune escape during tumor evolution while demonstrating the power of live-cell phenotype-guided omics to uncover transient adaptive states that would otherwise remain inaccessible.

**Fig. 5.**
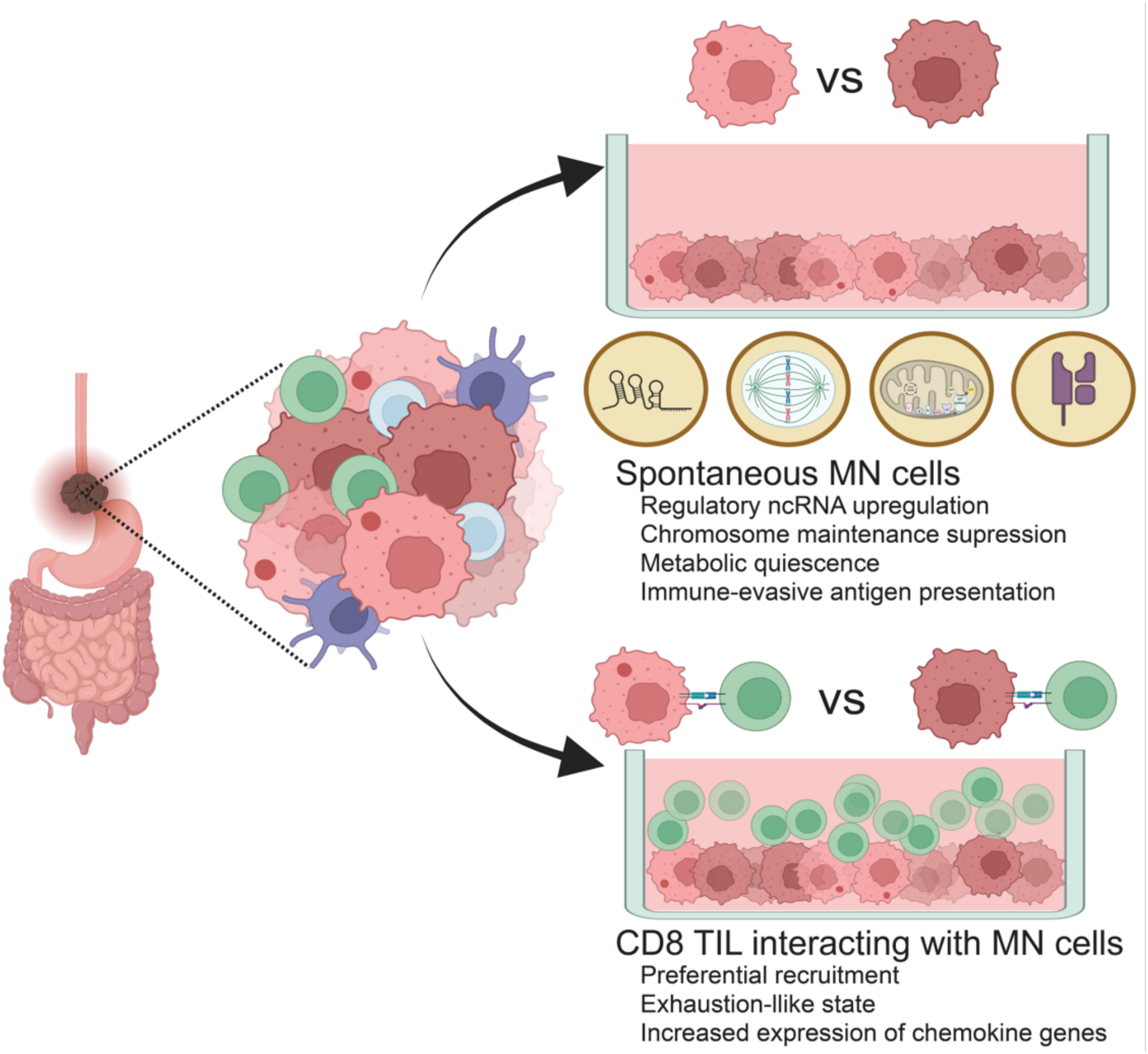
Main findings in spontaneously occurring micro-nucleated cells. Schematic representation of the biological observations from single-cell RNA sequencing and coupled in vitro experiments in micronucleated cells of esophageal adenocarcinoma origin. Observations from scRNA-seq of matched MN and non-MN cells in monoculture tumor cells of EAC patient-derived organoids were experimentally confirmed in cell line models. Tumor-immune interacting pairs were prospectively isolated and subjected to sc-RNA sequencing where the molecular findings resonated with long-term live cell imaging based behavioral data.

## Methods

### Statistical Analysis

The statistical tests used are indicated in the figure legends where the corresponding p value and the level of significance for the rejection of null hypothesis (no difference between the groups) is mentioned accordingly. GraphPad Prism version 10 was used to perform the statistical analyses, as shown in the bar graphs and dot plots. The statistical tests used for next generation sequencing data through specific R packages are described in the corresponding methods section.

### Patients derived organoids and cell cultures

#### Patient samples

Patient data and material from the three esophageal adenocarcinoma patients were used according to the code of conduct for responsible use and the code of conduct for health research, as stated by the Federation of Dutch Medical Scientific Societies. The study was approved by the Ethics Committee of Amsterdam University Medical Center (IRB# METC 2013_241 and METC 2020_187). Informed consent was obtained from all patients for use of biopsy materials in research and genomic analyses.

#### Esophageal cancer organoid cells

Primary tumor tissues were obtained from non-metastatic treatment-naive patients with EAC via endoscopic ultrasound-guided biopsies. The organoid lines used were B1-038-V0 (Pt #1), AMC-546-EAC (Pt #2), and AMC-531-EAC (Pt #3). Following excision, the tissue samples were enzymatically digested in a solution containing 1mg/mL liberase (TH; Roche, #5401135001), 10μg/mL DNase I (Roche, # 10104159), and 10 μmol/L Y-27632 dihydrochloride (Tocris, #1254) for 1h at 37°C using a Gentle-MACS dissociator (Miltenyi Biotec, Bergisch Gladbach, Germany). The resulting single-cell suspensions were embedded in Cultrex BME, Type 2 (Bio-Techne, #3532-010-02), and subsequently cultured as three-dimensional (3D) organoids in IntestiCult™ Organoid Differentiation Medium (Human) (Stemcell Technologies, #100-0214), supplemented with 100 μg/mL primocin and 10 μmol/L Y-27632 dihydrochlo-ride (Tocris, #1254). The organoids were passaged biweekly, with successful cryopreservation and recovery of cultures routinely achieved. Molecular characterization of these organoid lines was performed using shallow DNA sequencing, which confirmed the presence of chromosomal instability (CIN) (Additional 3).

For subsequent experimental procedures, organoids were transitioned into a two-dimensional (2D) culture system. Organoids were dissociated into single cells using TrypLE™ Express Enzyme (Gib-co™, #12604013) and plated in 6-well plates. The 2D cultures were maintained in the same IntestiCult™ Organoid Differentiation Medium and regularly passaged using TrypLE.

#### Tumor-infiltrating lymphocyte (TIL) isolation and expansion

Fresh tumor tissue was mechanically and enzymatically dissociated into single-cell suspensions. Following tissue digestion, a fraction of the isolated cells was used for tumor-infiltrating lymphocyte (TIL) isolation and expansion. TILs were cultured in T-cell medium consisting of RPMI-1640 (Gibco, #R8758) supplemented with 10% human AB serum (MP Biomedicals, # 92931949), β-mercaptoethanol (Gibco, #21985-023), 0.2% primocin (InvivoGen,# ant-pm-05) and recombinant human IL-2 (6000 U/mL) (18*10^6 IE, VUMC apotheek, M003854). Cells were maintained at 37°C in a humidified incubator with 5% CO₂ for 14 days, with half of the culture medium replaced every 2–3 days, or cultures were split as required.

For rapid expansion (REP), 1 × 10⁵ expanded TILs were co-cultured with irradiated allogeneic peripheral blood mononuclear cell (PBMC) feeder cells from two different donors at a 1:200 TIL-to-feeder ratio in G-Rex 24 well plates (Wilson Wolf Manufacturing Corp MS, #80192M).

The cells were stimulated with 30 ng/mL anti-CD3 antibody (OKT3, Thermo fisher, #16-0037-81) in REP medium consisting of 50% T-cell medium and 50% AIM-V (Gibco, #12055091) supplemented with 3000 U/mL recombinant human IL-2 and 0.2% Primocin. On day 5, half of the culture medium was replaced with fresh REP medium (50% T-cell medium, 50% AIM-V, supplemented with 3000 U/mL IL-2, without OKT3). Cultures were maintained for an additional 9 days with regular medium (50% T-cell medium and 50% AIM-V supplemented with 3000 U/mL recombinant human IL-2 and 0.2% primocin) replacement and splitting as required. The expanded TILs were harvested, cryopreserved, or used for downstream experiments and immunophenotypic characterization.

CD8⁺ T-cell enrichment

Following rapid expansion, CD8+ T cells were isolated from bulk TIL cultures using Dynabeads™ Human CD8 (Thermo Fisher Scientific, # 10302653), according to the manufacturer’s instructions. Briefly, expanded TILs were incubated with CD8-specific magnetic beads to positively select for CD8+ T cells. Following magnetic separation, the enriched CD8+⁺ T cell fraction was washed, counted, and used for downstream co-culture experiments and immunophenotypic characterization.

#### Cell lines

Human esophageal adenocarcinoma cell lines OE-33, OE-19, and FLO-1, and the human gastric adenocarcinoma cell line AGS were kindly provided by Sarah Dirk, and the two patient organoid tumor cells 081R and 289B were kindly provided by Maarten F. Bijlsma, Amsterdam Medical Center. The cell lines were maintained in RPMI-1640 supplemented with 10% FBS and penicillin/streptomycin solution. KYAE-1 cells were purchased from DSMZ, Germany (#ACC 703) and maintained in RPMI-1640 supplemented with equal parts Ham’s F12 (Thermo Fischer Scientific # 11765054), 20% FBS, and antibiotic solution.

### CIN-seq

#### Live cells staining

60 K EAC cancer cells were seeded on 8-well imaging chamber (ibidi, # 80806) two or three days before until 80% attachment was reached. One day before the experiments, the cells were incubated in DMEM supplemented with 15µM photoactivatable dyes, PA Janelia Fluor 549 (Tocris, 6147) for 15 minutes. Then, the cells were washed with PBS twice and incubated in 200ul organoid differentiation medium supplemented with nuclear stain dye SPY650-DNA (Spirochrome) (1:2000 dilution, λex: 652 nm, λem: 674 nm).

#### Real-time imaging analysis of micronucleated cells (MNs)

An 8-well chamber seeded with cells was placed in the cell incubator of an ultrawide field-of-view optical (UFO) microscope. The raw images were initially processed using StarDist(54), enabling the successful segmentation of both nuclei and their micronuclear counterparts. Following automatic segmentation, cells with micronuclei were identified using the fixed-radius near-neighbor search method. A nucleus is classified as micro if its size *S_micro_* (measured as μm^2^) falls within the threshold range *S_micro_* ∈ [9.30, 124]. These thresholds were determined from average distance values obtained from processing 400 of annotated nuclei-micronuclei pairs, which were used as training data for autonomous micronuclei detection(23). After identifying the cells carrying micronuclei (Fig. S 1a), we performed additional steps to eliminate uncertain cases. If a micronucleus was equally likely to belong to more than one main nucleus, the nucleus was discarded. A ‘shared’ micronucleus introduced uncertainty regarding which nucleus underwent CIN. Additionally, the brightness of the micronuclei was assessed, and if the fluorescence intensity ratio of the micronuclei (*I_micro_*) to the main nucleus (*I_main_*) was below 0.5, the detected micronuclei were discarded. Owing to the heterogeneity in cell morphology and features in the organoid lines, real-time imaging analysis pipelines were processed with minor modifications per sample. The cells from Pt #1 prefer to form colonies so the majority of the detected MNs were located in the outermost layer of the colonies. The MNs from Pt #2 & Pt #3 are available to be detected evenly regardless of where the MNs located, as the cells distributed evenly on the surface of imaging chamber.

#### Micronucleated cells isolation & sequencing

MN cells processed through the CIN-seq pipeline and sorted using BD FACS Melody into 384-well plates pre-filled with barcoded primers were subsequently frozen, followed by single-cell RNA library preparation and sequencing (150,000 reads/cell) using the dA-tailing (VASA)-sequencing service procedures. For VASA-sequencing, mRNA from each cell was reverse transcribed into complementary double-stranded DNA (cDNA). Subsequently, all contents from each well were pooled, followed by in vitro transcription, library preparation, and Illumina sequencing through vast transcriptome analysis of single cells by the dA-tailing (VASA)-sequencing service provided by Single Cell Discoveries Crop (Utrecht, Netherlands).

### Spatial-co-CIN-seq

Micronucleated EC cells are detected by the method mentioned above.

#### CD8 TIL live cells staining

CD8+ T cells were incubated in 12-well plates (Greiner Bio-one, 665180) after thawing for two or three days. One day before the experiment, 500 K CD8+ T cells were stained with the membrane dye PHK67 (Sigma-Aldrich, #MINI67-1KT), according to the manufacturer’s instructions. The cells were then incubated in RPMI supplemented with 15µM photoactivatable dyes, PA Janelia Fluor 549 (Tocris, 6147), for 15 min. Cells were washed twice with PBS and then incubated in 1000µl TILs medium supplemented with nuclear stain dye SPY650-DNA (Spirochrome) (1:2000 dilution, λex: 652 nm, λem: 674 nm).

#### Real-time image analysis of CD8+ T cells and tumor cell engagement

An 8-well chamber seeded with EC cancer cells was placed in the cell incubator of an ultrawide field-of-view optical (UFO) microscope. Per chamber, 120 K CD8+ T cells were loaded drop by drop and averaged into the individual chamber. Micronuclei were detected as described previously. The raw nuclear images containing both tumor and CD8+ T cells were first segmented using StarDist, which accurately detected both nuclei and associated micronuclei. The PKH67 membrane channel was also processed using StarDist to identify CD8+ T cells. Nuclei overlapping with PKH67 positive regions were classified as CD8+ T cells, whereas the remaining nuclei were classified as tumor cells. Following identification of nuclei carrying micronuclei (Fig. S 1a), additional image analysis steps were performed to identify interacting CD8+ T cells (Fig. S 5a). A CD8+ T cell was defined as interacting with a tumor cell at frame t when the Euclidean distance between their centroids was less than 20 pixels. CD8+ T cell were further classified as engaging if they continued to interact with the same tumor cell from frame t to t + Δ t, where Δ t ≥ 1. Identified interacting pairs were labelled using photo activation of the PA dye. These interaction and engagement events were identified by integrating the trajectories of tracked tumor cells and CD8+ T cells over time. The organoid line and tissue-resident CD8+ T cells from AMC-546-EAC (Pt #2) were cell models for spatial co-CIN-seq.

#### Isolation and sequencing of interacting CD8+ TILs and tumor cells

Tumor cells and CD8+ T cells processed through the spatial co-CIN-seq pipeline were sorted using PA signal on tumor cells and PA with membrane signal on CD8+TILs via BD FACS Melody into 384-well plates pre-filled with barcoded primers were subsequently frozen, followed by single-cell RNA library preparation and sequencing (150,000 reads/cell) using SORT-seq, a single-cell transcriptomics method based on FACS sorting into 384-well plates performed by the outsourced single cell discoveries. Quality control (QC) measures were applied to include qualified cells identified by mitochondria ratios lower than 38%, gene counts between 100 and 15,000, and gene reads below 200,000. After QC, the cells that passed QC were used for downstream analyses (Table S2).

Please see supplementary section for additional methods and related information, key reagent list is provided in supplementary table S16, and antibodies used in the study are enlisted in supplementary table S17.

## Data Availability

The main data supporting the results of this study are available in the paper and its Supplementary Information. The data generated in this study, including the source data and the data used to make the figures, will be available upon request. The submission to a public repository will be made available at the time of publication.

## Code Availability

The code used for sequencing data analysis in this study will is available on GitHub before publication.

## Acknowledgements

We thank the patients and their families for their consent and participation in the cancer research. We thank the biobanking team at the University Medical Center, Amsterdam, for providing samples. Patient-derived EAC lines for metabolic studies were a kind gift from Maarten F. Bijlsma from the UMC, Amsterdam. K. Brugman and R. Ziberna, at UMC Amsterdam, are thanked for their comments on the metabolic and immune cell experiments. We acknowledge the support of J. Storteboom at Erasmus University Medical Center (Erasmus MC) for our custom-built microscope and thank the Information Technology (IT) department at the Department of Molecular Genetics, Erasmus MC, Rotterdam for high performance computers. We thank M. Sanders for immune cell coculture related advice, and E. Bindels, EMC Rotterdam for NGS related support.

M.P.C. acknowledges support from the European Research Council (Consolidator Grant 101170335), the Oncode Institute, NWO (the Netherlands Organization for Scientific Research) Vidi and Aspasia Grants, Stichting Ammodo Grant, and Erasmus MC-TU Delft-EUR Flagship Grant. We thank the Josephine Nefkens Cancer Program for infrastructural support. T.Y.C. acknowledges PhD fellowship support provided by the Ministry of Education in Taiwan. S.D. acknowledges funding support from the KWF (Dutch Cancer Society), Oncode Institute, and NWO Vidi.

## Contributions

M.P.C. and S.D. conceptualized the study. T.Y.C. acquired data and drafted the manuscript. M.A. generated the PDOs and established protocols for tumor and immune cell expansion. L.Y. developed the imaging and photo-activation platform together with M.P.C and M.T.L.C performed bioinformatic analysis and manuscript drafting. J.H. performed confocal microscopy and molecular experiments. C.G performed the biochemical experiments under the supervision of J.S. J.M. performed the flow cytometry and analyzed the data. J.V.V., L.N. and T.E. established the sequencing-related protocols and acquired data. T.C.C. performed the image-analysis. S.G. provided biological insights, acquired the data, and drafted the manuscript. S.D. provided clinical support, samples, supervision, and comments. M.P.C. supervised the project, finalized the draft, and provided support.

## Supplementary Figures legends

**Supplementary Fig. S1:**
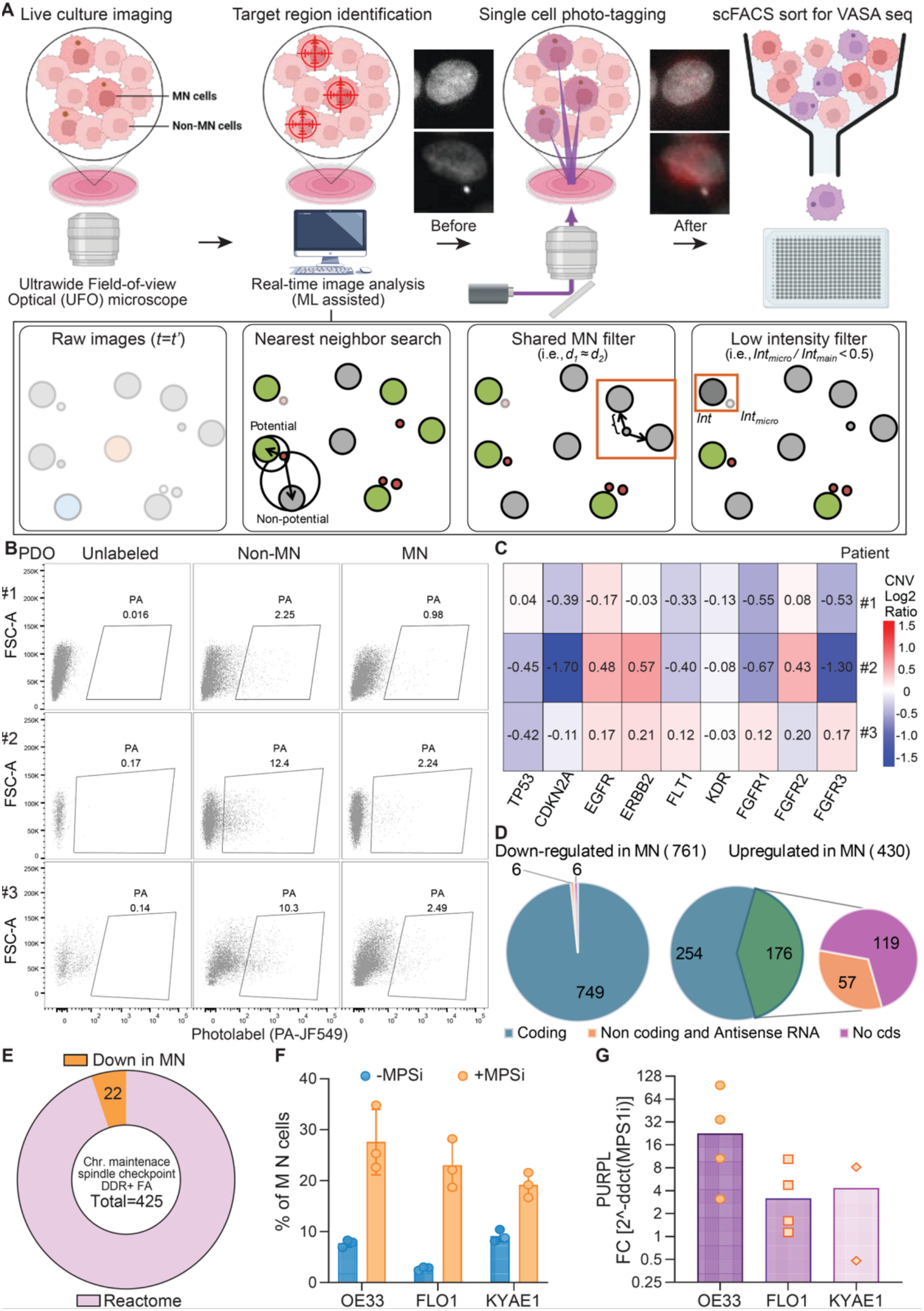
CINseq enables selective isolation and profiling of spontaneously occurring micronucleated cells: (A) Schematic explanation of workflow explaining selection, photolabeling and isolation of matched micronuclei and non-micronuclei cells in patient derived organoids. (B) FACS plots showing frequency of photo-labelled MN and non-MN cells in three cultures of patient derived organoids, gating strategy is explained in Additional 2. (C)Copy number variation for selected genes as identified by the shallow whole genome sequencing on patient derived organoid, log2 ratio of 0 represents the normalized neutral baseline; positive values indicate relative copy-number gain, while negative values indicate relative copy-number loss per sample. (D) Differential gene expression analysis between MN and non-MN cells from three samples show almost twofold downregulation of genes, and more than half of the upregulated genes were non-protein coding. (E) Parts-of-whole plot showing a downregulation of 5% of the total genes involved in chromosome maintenance (Table S 3-6). (F) Dot plot of data from two independent experiments and three regions of interest showing increase in the frequency of micronucleated cells after MPS1 inhibitor treatment in three EAC cells lines. (G) Bar graph showing change in PURPL expression with MPS1 inhibitor treatment in three EAC cell lines, each data point represents an independent experiment averaged values from four technical replicates.

**Supplementary Fig. S2.**
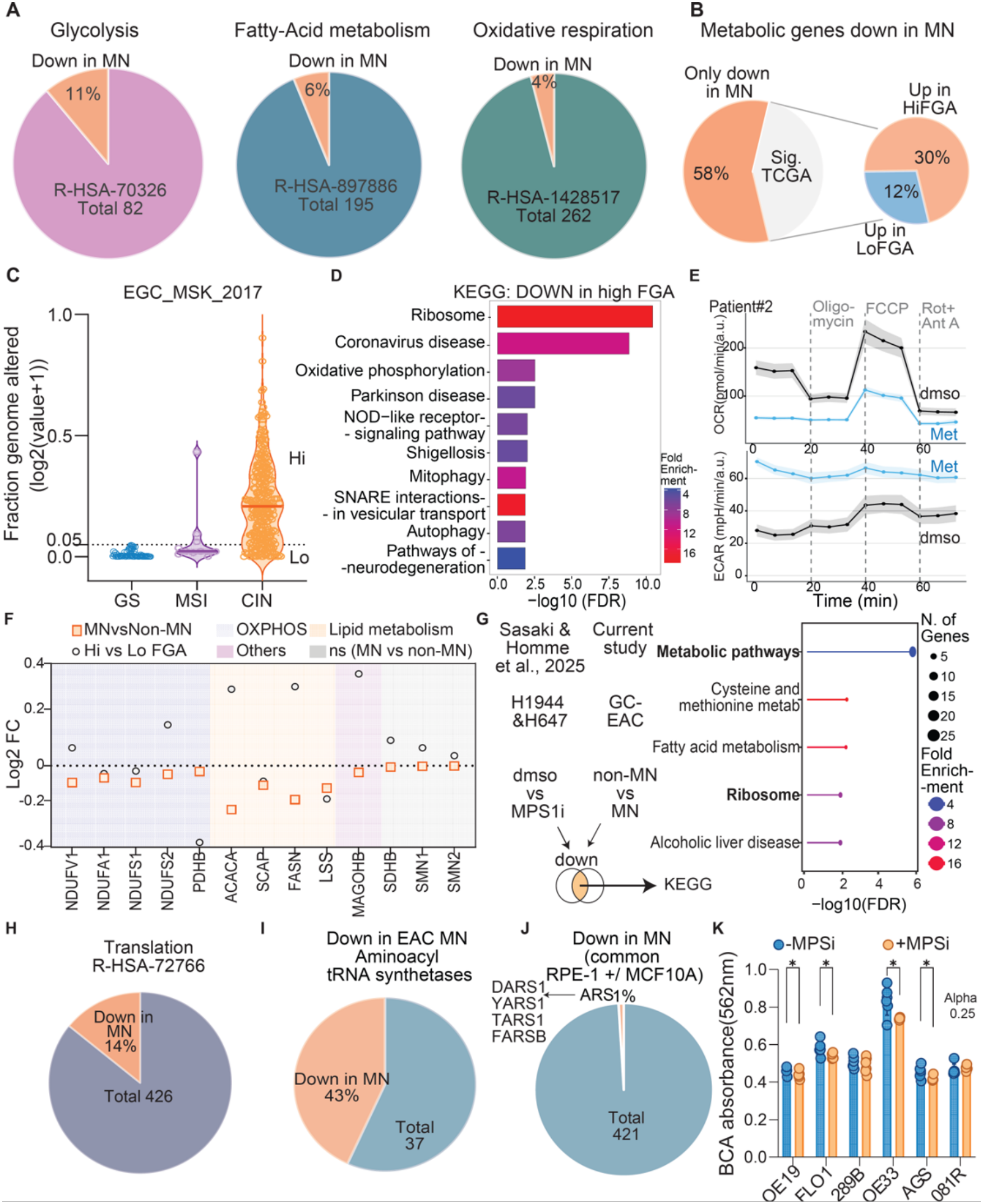
Suppression of metabolic and biosynthetic genes in EAC-MN cells is shared with experimental models. (A) Pie charts showing frequency of downregulated genes in spontaneously occurring MN compared to non-MN in three EAC patient derived organoids associated to glycolysis, fatty acid metabolism, and oxidative respiration. (B) About 30% of the total downregulated metabolic genes in MN were also downregulated in high FGA EAC patients. (C) Violin plot with frequency distribution of esophageal adenocarcinoma patients showing genomically stable patients (GS, n=60) had the least altered fraction of genome, followed by microsatellite instable (MSI, n=10), and the most in chromosomally instable (CIN, n=270), therefore a cutoff value of 0.05 was used for patient stratification into high and low FGA. (D) The downregulated genes in high FGA group compared to low FGA enriched for metabolism and ribosome related gene networks. (E) Seahorse metabolic assay shows oxygen consumption and extracellular acidification rate in one patient derived organoid after control or metformin treatment. (F) Expression pattern of the genes reported to be metabolic vulnerability in gastric cancers, in MN versus non-MN; and high versus low FGA groups. (G) GO-BP enrichment analysis of genes commonly downregulated in spontaneous MN and induced MN in one of the lung cancer cell lines show translation and metabolism associated terms. (H) Pie distribution showing about 14% of total Translation Reactome genes were downregulated in spontaneous MN cells compared to non-MN. (I) Of the 37 ARS associated genes captured by scRNAseq, 16 were significantly downregulated in MN compared to non-MN in 3 EAC PDOs. (J) ARS subclass contributed to 1% of the commonly downregulated genes in spontaneous MN. (K) Biochemical protein estimation of cells treated with MPS1 inhibitor, bar plot is representative of two independent experiments with six replicates each (*p<0.1, alpha threshold 0.25, unpaired t-test).

**Supplementary Fig. S3:**
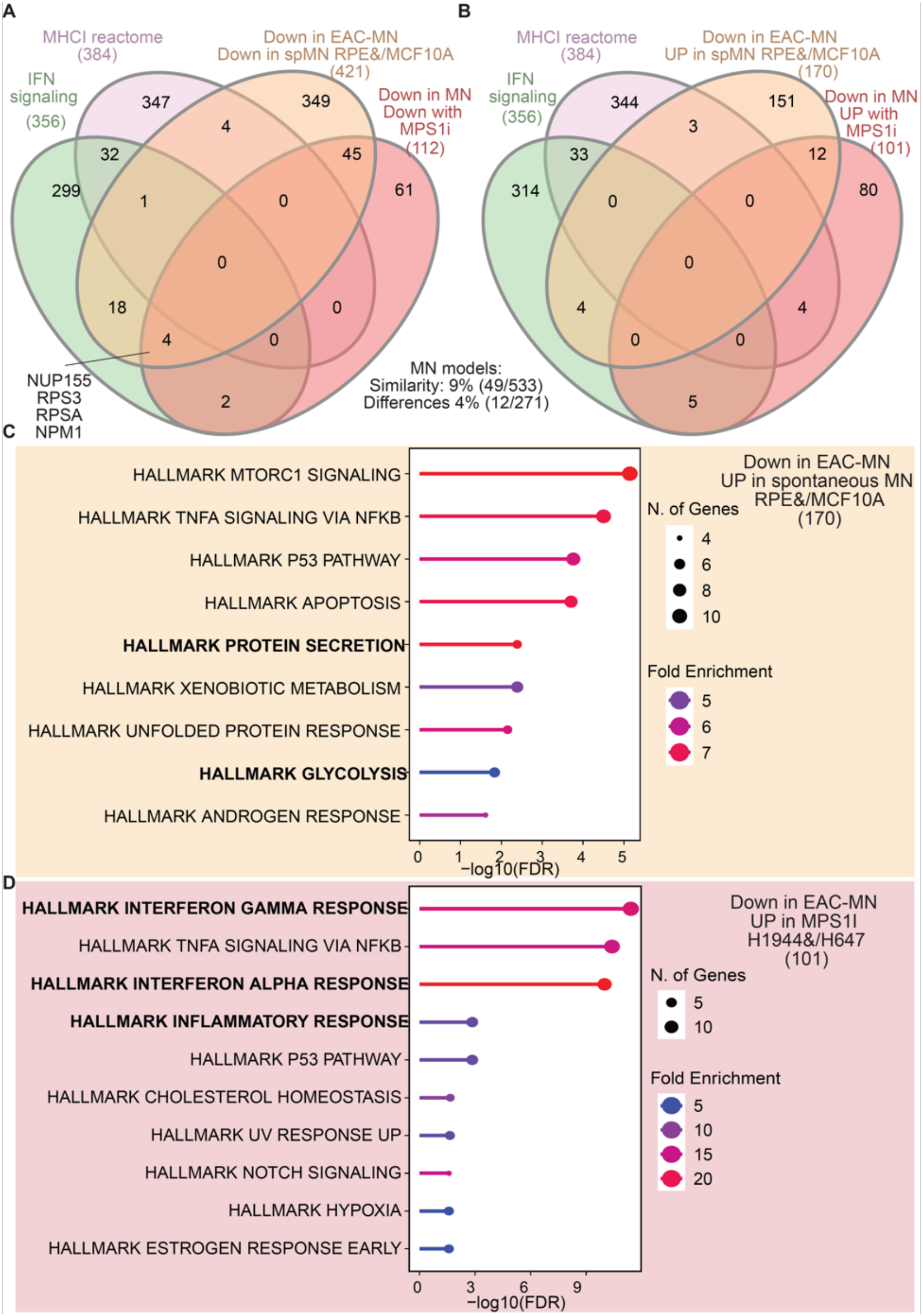
Spontaneous and induced MN diverge at interferon signaling pathways: (A) Overlay of MHCI and IFN reactome protein coding genes with commonly downregulated genes in spontaneous or MPS1 inhibition induced micronuclei cells compared to non-MN cells showing 9% of gene downregulated in all MN conditions, four of which are associated with IFN signaling including NPM1. (B)Overlay of MHCI and IFN pathways genes with genes downregulated in EAC-MN but upregulated in spontaneous model of MPS1 inhibition induced model. (C) GO enrichment against Hallmark MSigDB for genes downregulated in spontaneous MN from EAC PDOs but upregulated in spontaneous MN from MCF10A or RPE1.(D) Genes downregulated in spontaneous MN but upregulated in MPS1i induced MN enriched for interferon signaling pathways suggesting it to be the most divergent molecular program between two models on MN formation.

**Supplementary Fig. S4:**
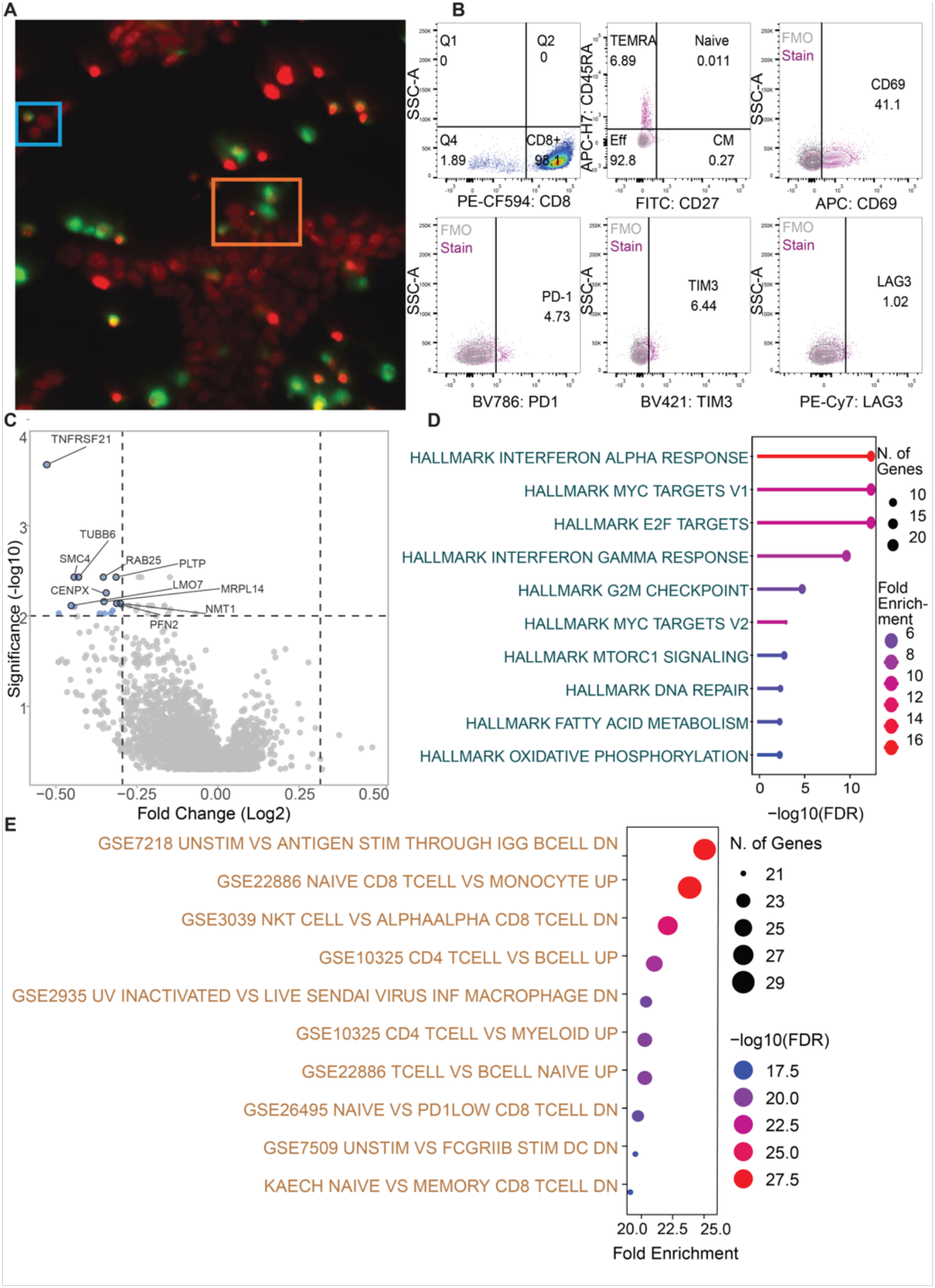
Adaptive immune evasive programs in MN cells and interacting MN-T : (A) Co-culture image showing CD8 TIL (green) interacting with MN (orange box) or non-MN (blue box). (B) Immune phenotypic profile of isolated and expanded tumor infiltrating CD8 T cells used for the autologous co-culture from patient #2 (gating strategy in supplementary figure 11). (C) Volcano plot showing differentially expressed genes; (D)Hallmark MSigDB enrichment of genes downregulated in MN cells compared to non-MN cells after interaction with CD8 TILs in co-culture. (E) Immune signature database enrichment of downregulated genes in MN-T (CD8 TILs interacting with MN) compared to non-MN-T.

## Supplementary information and additional data

This file contains Supplementary Methods descriptions for Table Ss 1–18 (supplied as separate spreadsheets), and additional data 1–12.

