## Supplementary Information for "Imaging-coupled omics reveals immune-evasive states of spontaneously micronucleated cells in esophageal adenocarcinoma"

*Corresponding authors: m.p.chien@erasmusmc.nl, s.derks@amsterdamumc.nl, s.garg@ersmusmc.nl

### Table of contents



| | |
|---|---|
| Supplementary information | 1 |
| Additional Data | 3 |
| Supplementary tables | 15 |
| Supplementary methods | 16 |
| Shallow whole-genome sequencing | 16 |
| Single cell VASA sequencing | 17 |
| Coding RNA analysis | 17 |
| Copy number variation inference | 18 |
| Non-coding RNA analysis | 18 |
| RNA interference for knockdown | 20 |
| Confocal imaging | 20 |
| Drug treatment | 20 |
| Differential gene expression analysis from co-culture | 24 |
| References | |

### Additional Data

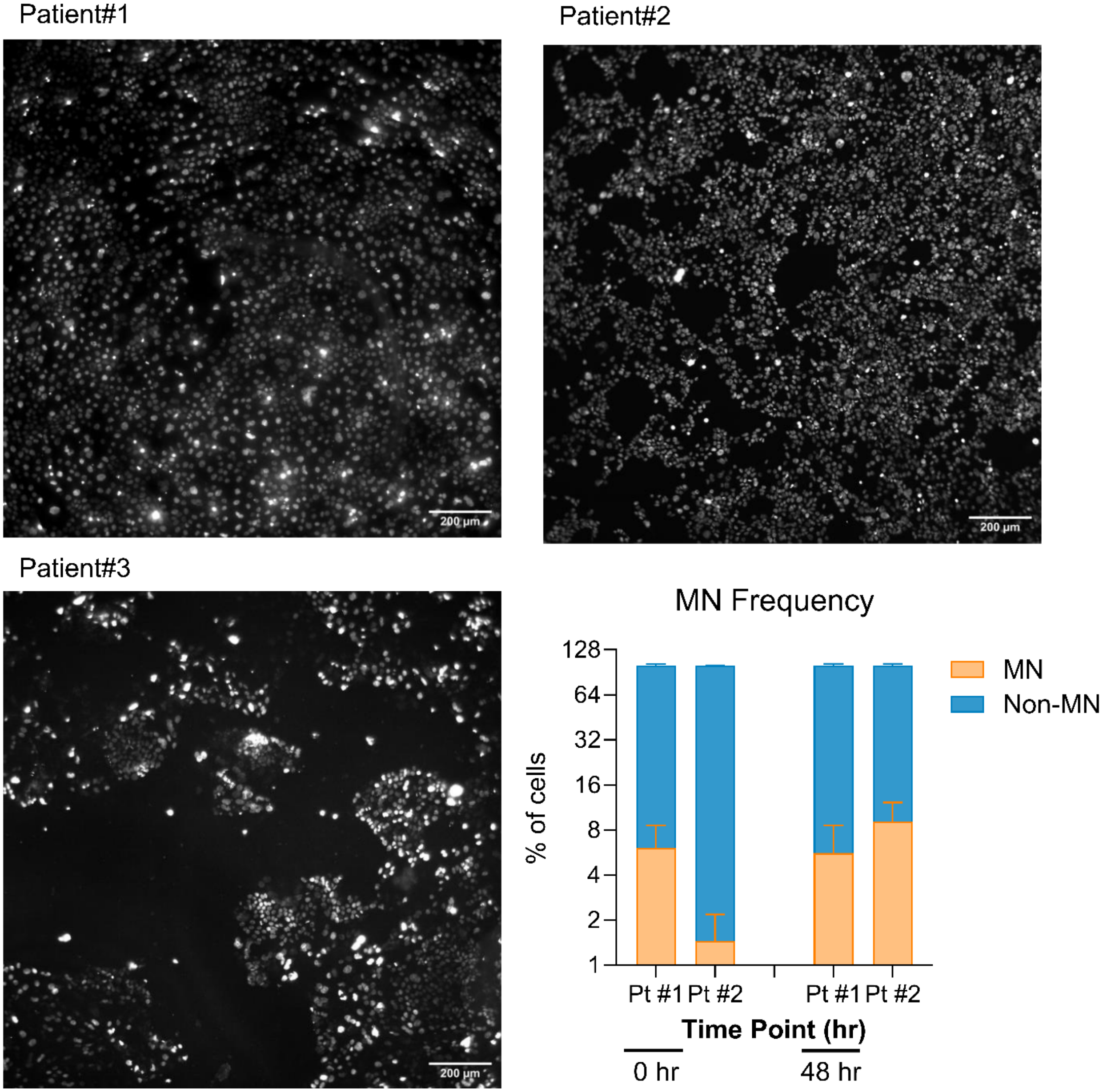


**Additional Data 1**: UFO2 images showing MN and non-MN cells frequency distribution in three GC-EAC patient organoids. The bar graph shows that the frequency of MN cells remains similar in long term recording for the two patients imaged for 48 hours. Change in the frequency distribution for patient 2 is likely due to spontaneous cell death in non-MN cells.

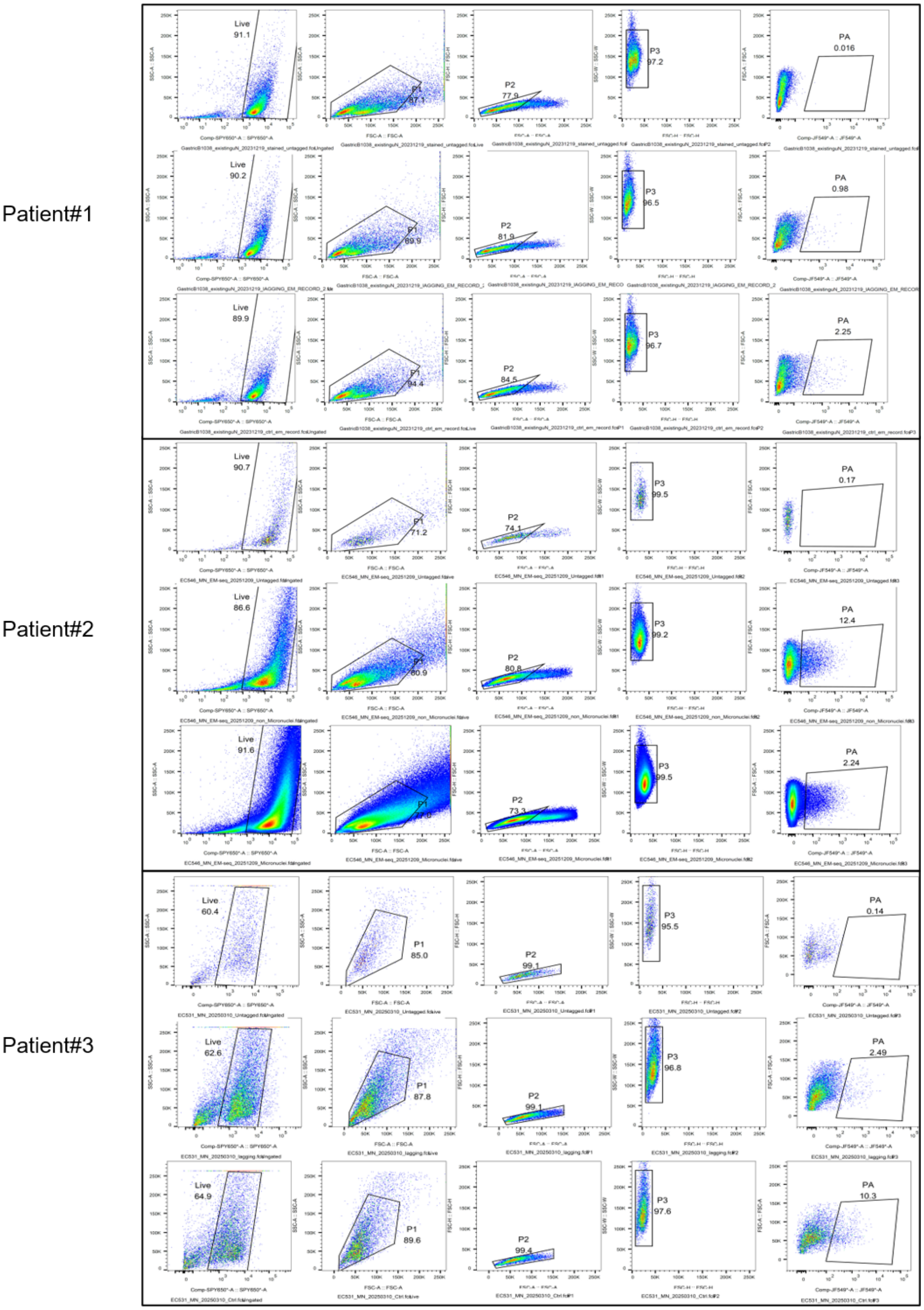


**Additional Data 2:** FACS plots showing gating strategy, viability and photolabeling in three GC-EAC patients, across 3 imaging-photoactivation dishes per sample, first row per sample is the untagged control, second row for MN and third for non-MN cells..

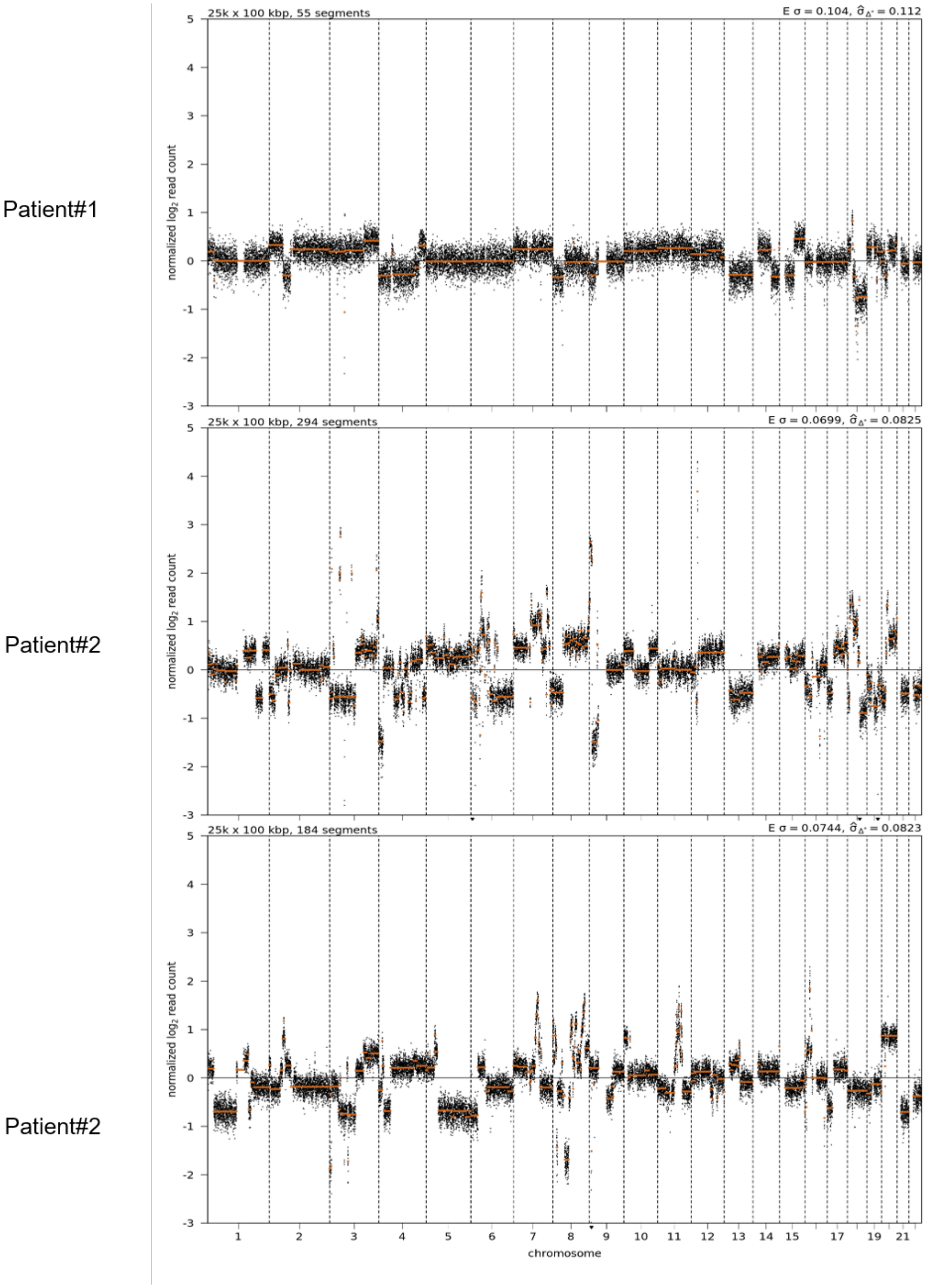


**Additional Data 3**: Shallow DNA sequencing from bulk cell population for three patient derived organoids depicting gain or loss in positive and negative y-axis per chromosome (x-axis).

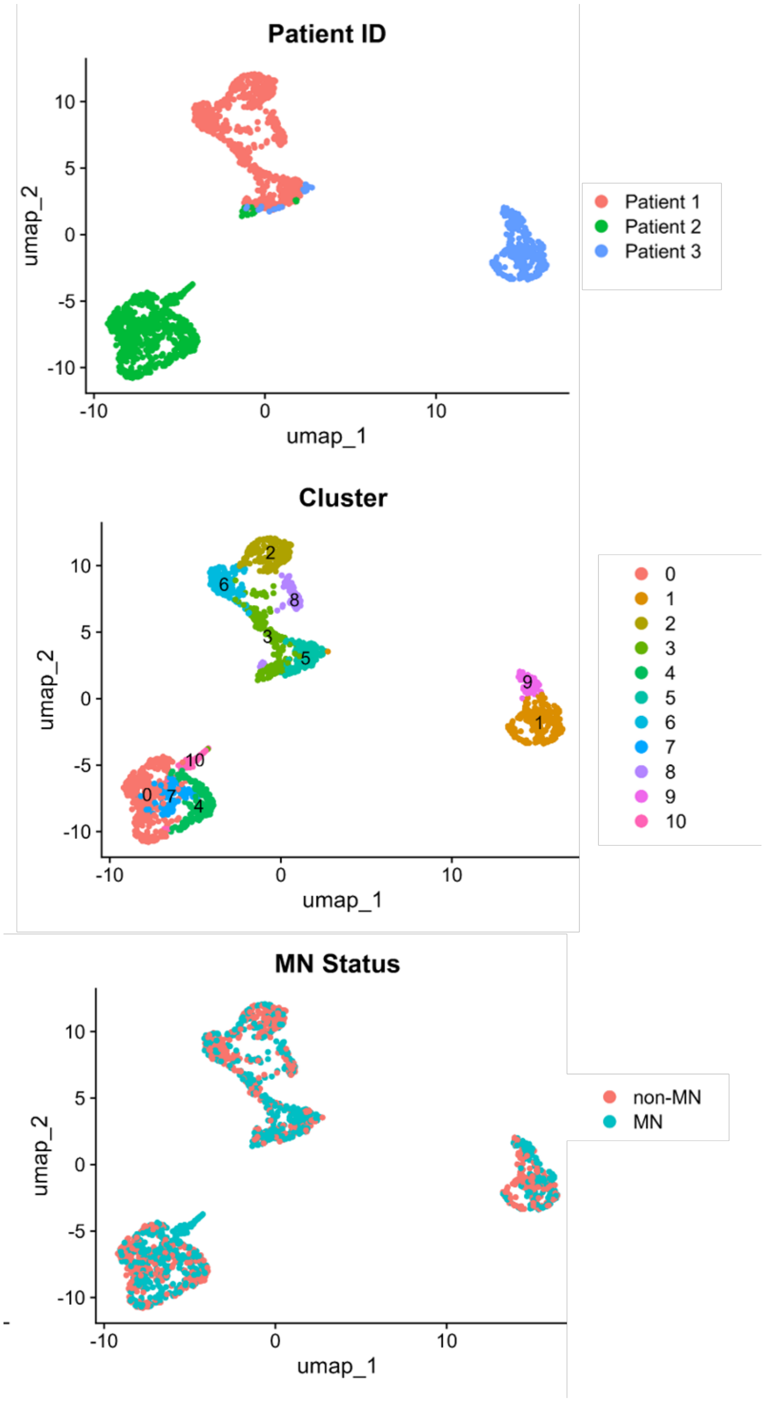


**Additional Data 4:** Classical uniform manifold approximation and projection can cluster patient and cell type level variance.(top and mid). UMAP plots show minimal clustering of MN and non-Mn cells when projected across principal components defining the major variance—meaning very small differences as can also be seen in the differential gene expression analysis projected on Volcano plot in figure 1c.

| **ncRNA** | **LogFC** | **P-value** | **Adj. P-value** |
|---|---:|---:|---:|
| ENSG00000250337 | 0.0748 | 0.000126 | 0.0184 |
| ENSG00000262117 | -0.866 | 0.000149 | 0.0205 |
| ENSG00000285219 | 0.749 | 0.000230 | 0.0262 |
| ENSG00000177337 | -0.332 | 0.000296 | 0.0305 |
| ENSG00000204054 | -0.461 | 0.000774 | 0.0572 |
| ENSG00000226051 | -0.622 | 0.00119 | 0.0737 |
| ENSG00000248323 | 0.649 | 0.00131 | 0.0780 |
| ENSG00000232624 | 0.453 | 0.00151 | 0.0846 |
| ENSG00000278970 | 0.504 | 0.00196 | 0.0989 |
| ENSG00000204929 | 0.0949 | 0.00294 | 0.125 |
| ENSG00000154608 | 0.178 | 0.00379 | 0.143 |
| ENSG00000235904 | 2.04 | 0.00427 | 0.152 |
| ENSG00000228412 | -0.426 | 0.00445 | 0.156 |
| hsa-miR-8485 | 0.238 | 0.014 | 0.17 |

| **Class** | **Genome Pos.** | **LogFC** | **P-val.** | **Adj. P-val.** |
|---|---|:---:|:---:|:---:|
| lncRNA | chr11:34661765\|34663288 | -0.379 | 1.77e-07 | 3.71e-04 |
| lncRNA | chr11:1182633\|1192448 | 0.840 | 6.13e-06 | 3.64e-03 |
| lncRNA | chr4:73743145\|73743716 | -0.880 | 1.20e-05 | 4.87e-03 |
| lncRNA | chr8:143915263\|143976702 | 0.534 | 3.59e-05 | 8.04e-03 |
| lncRNA | chr14:71704789\|71718496 | -0.0574 | 3.71e-05 | 8.17e-03 |
| lncRNA | chr3:53815823\|53818195 | -0.428 | 1.51e-04 | 0.0206 |
| lncRNA | chr12:114671502\|114672302 | 0.484 | 5.33e-04 | 0.04396 |

**Additional Data 5:** Predicted non-coding and regulatory RNA, and their differential expression between MN and non-MN cells in 3 GC-EAC patient derived organoids.

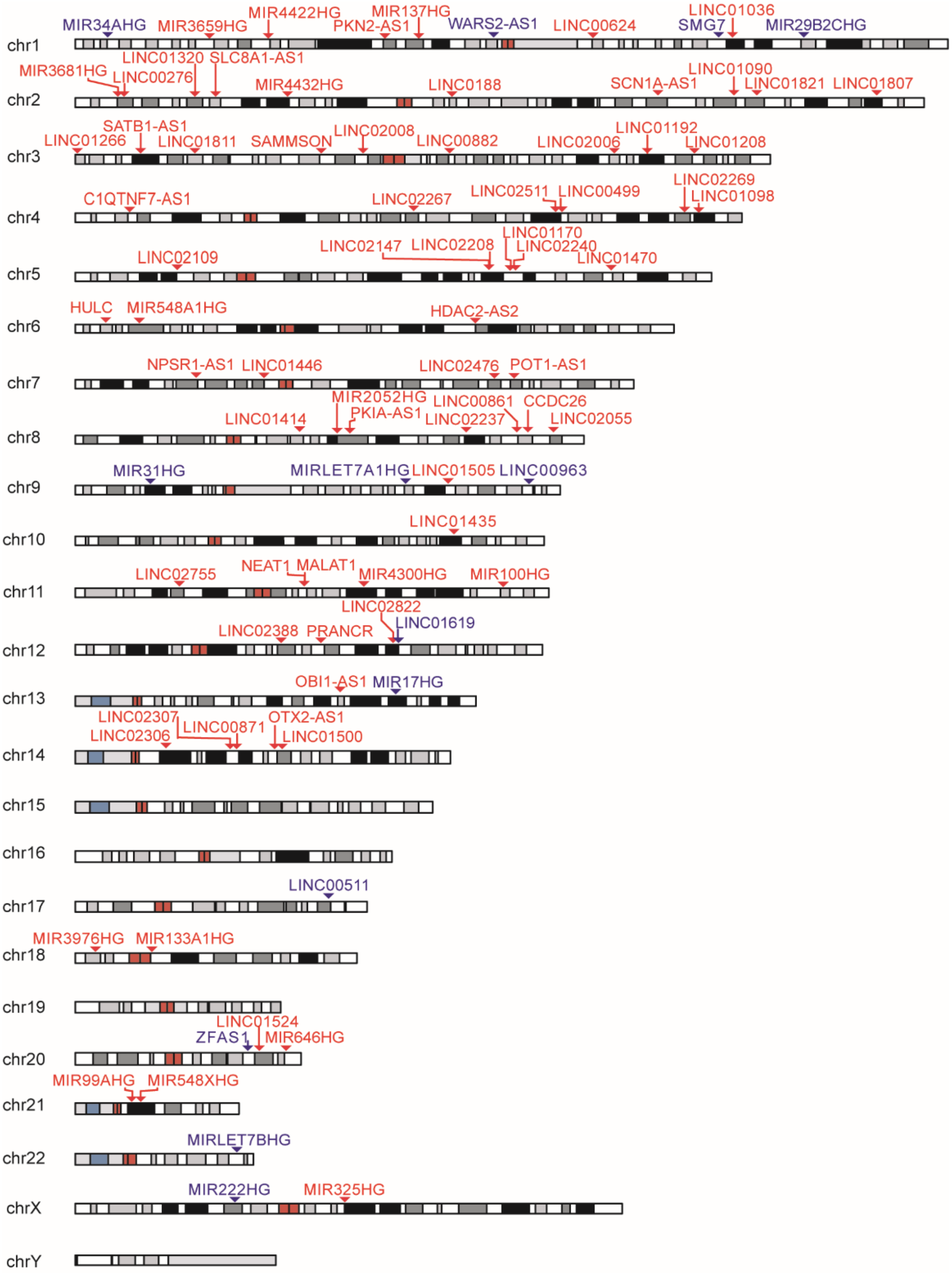


**Additional Data 6:** Ideogram showing the chromosomal location of long non-coding RNA(LncRNA) or Anti-sense RNA differentially upregulated (red arrow) or downregulated (blue arrow) in micronuclei cells.

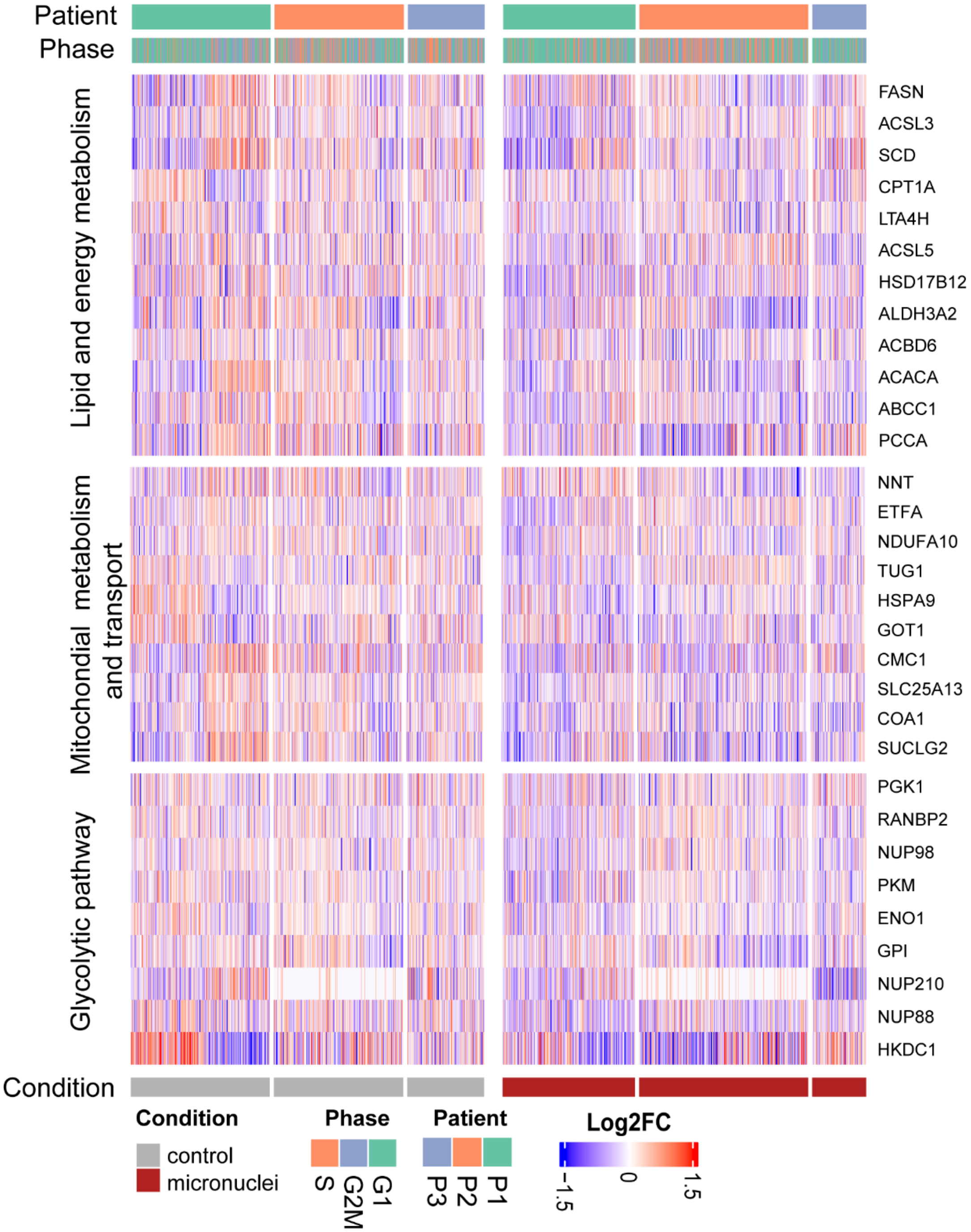


**Additional Data 7:** Heatmap from scRNA sequencing shows relative expression of selected genes from glycolytic, mitochondrial electron transport chain and fatty acid metabolism in 3 GC-EAC patients’ control and micronucleated cells.

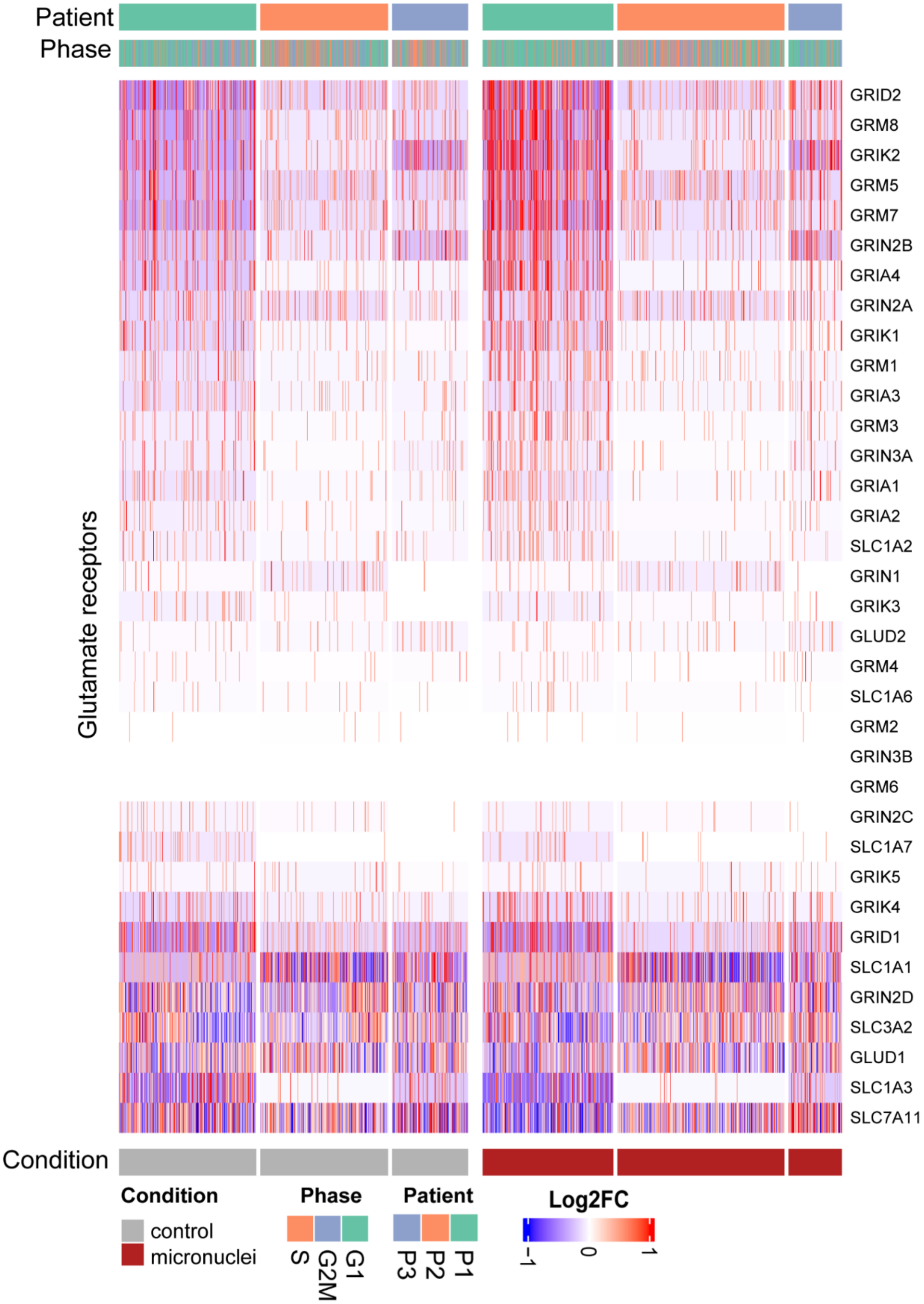


**Additional Data 8:** Heatmap from scRNA sequencing shows relative expression of glutamate receptors and ion channels in 3 GC-EAC patients’ control and micronucleated cells.

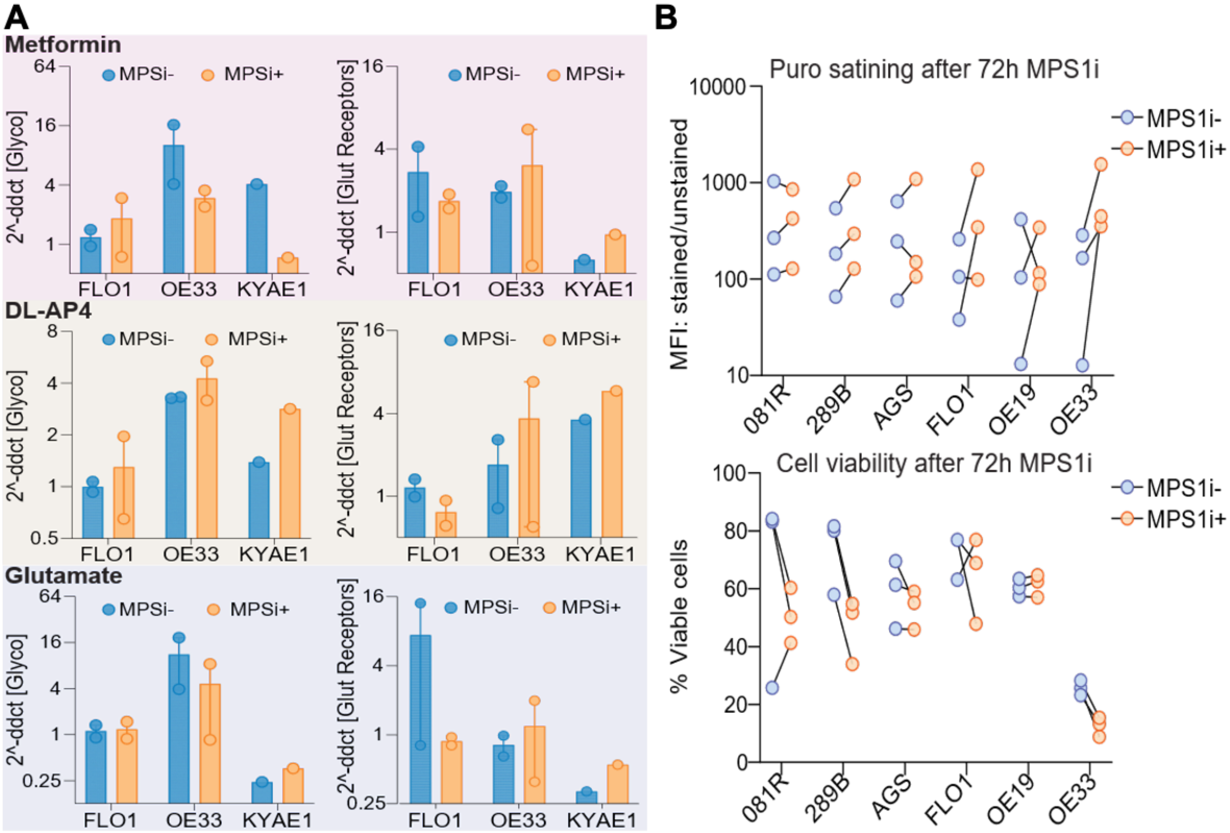


**Additional Data 9: A.** Bar plot showing gene expression changes in EAC cell lines with or without forced induction of CIN using MPS1 inhibitor showing suppression of glycolytic genes with metformin and glutamate with compensatory upregulation of glutamate receptors, suggesting metabolic plasticity in AC lines with CIN induction **B.** Paired dot plot showing mean fluorescence intensity of anti-puromycin antibody after 1h of puromycin pulse, and viability in EAC samples treated for 72h with MPS1 inhibitor.

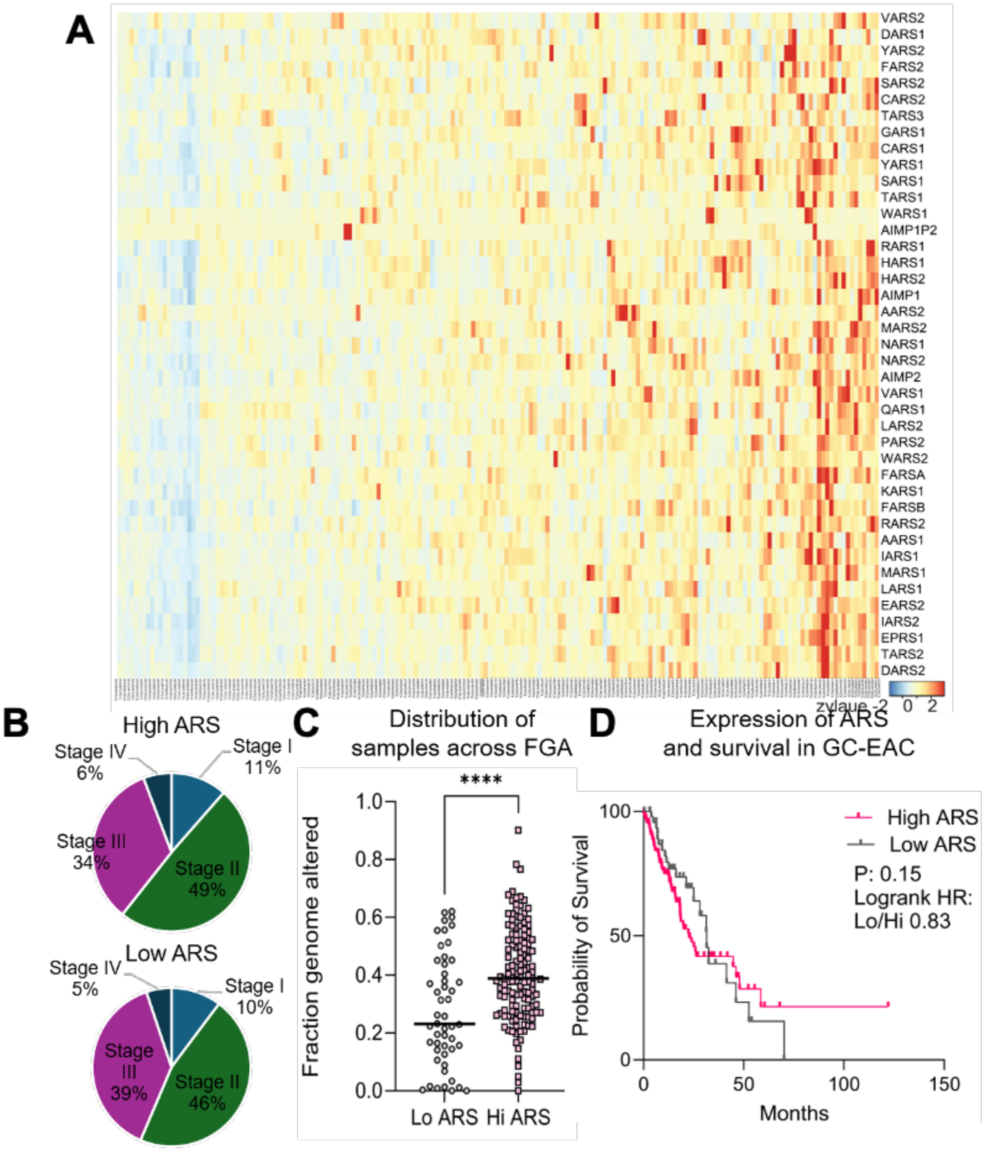


**Additional Data 10: A.**TCGA, GDC 2025 data from 185 gastro esophageal adenocarcinoma samples were ranked based on the expression of aminoacyl tRNA synthetases (ARS) and associated genes (n=41 genes). The first 50samples showing a lower expression in almost all genes were labelled as “lo” and the rest were marked as “hi”. Pie distribution in **B**. shows AJCC Pathological state in patients wherever available. Dot plot in **C**. Distribution of the frequency of altered genome in samples with low vs high levels of ARS expression. **D**.ARS expression did not show a significant impact on overall survival probability, but the survival curve of low ARS expression seem to cross-over the around 25 months.

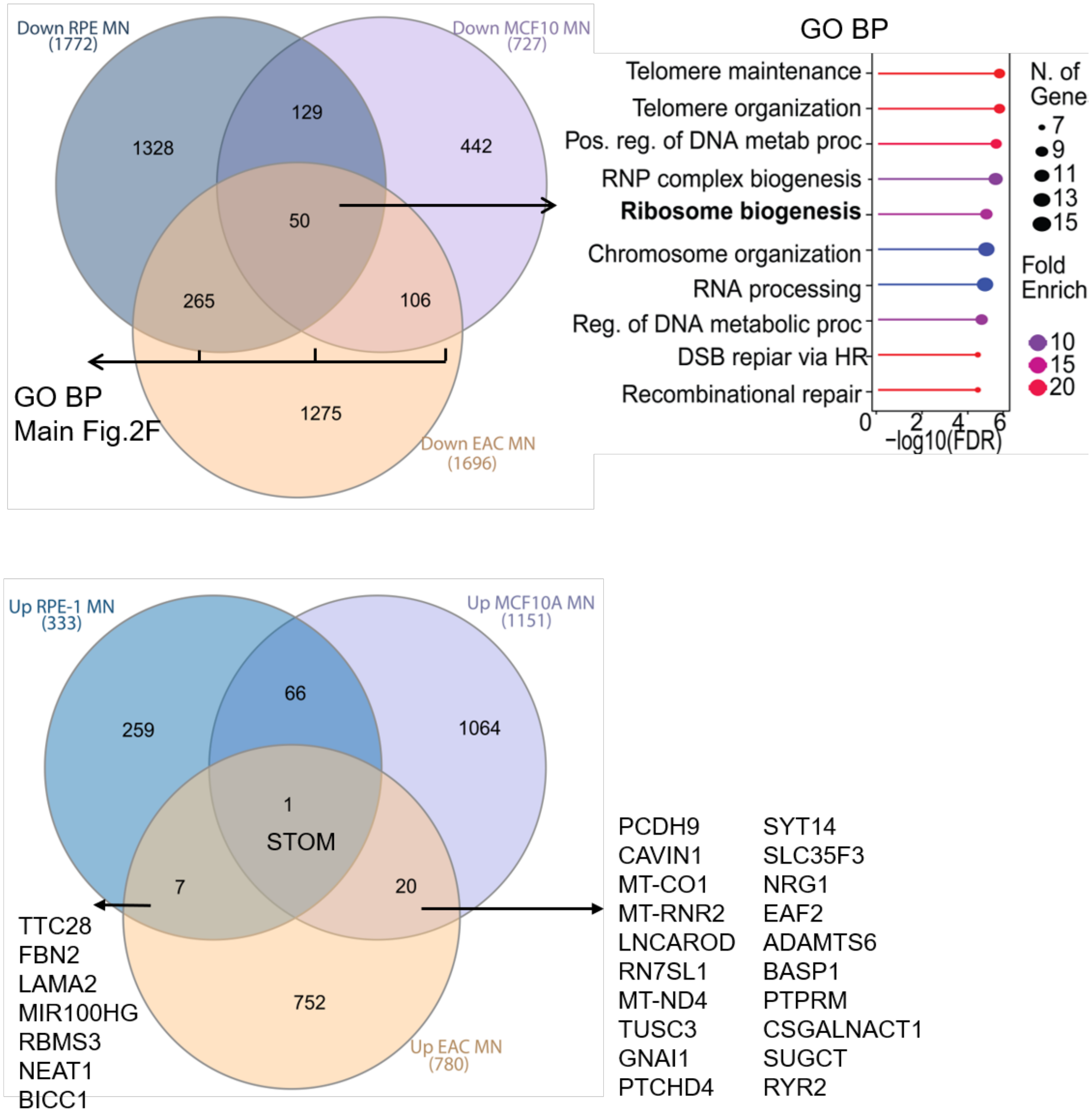


**Additional Data 11:** Common down and upregulated genes in MN vs non-MN cells published in Cosenza, Gaiatto & Erarslan Uysal et al.,Nature, 2025 and the scVASAseq of three GC-EAC pateint organoids. Differential expression analysis for PRE-1 and MCF10A was extracted from supplementary tabels and filtered on FDR of 1% and logFC of +/-0.25. MN vs non-MN DEG analysis from GC –EAC was filtered at padj less than or equal to 0.01, and Log2FC +/-0.05. Venn diagram prepared using web based InteractiVenn.net.

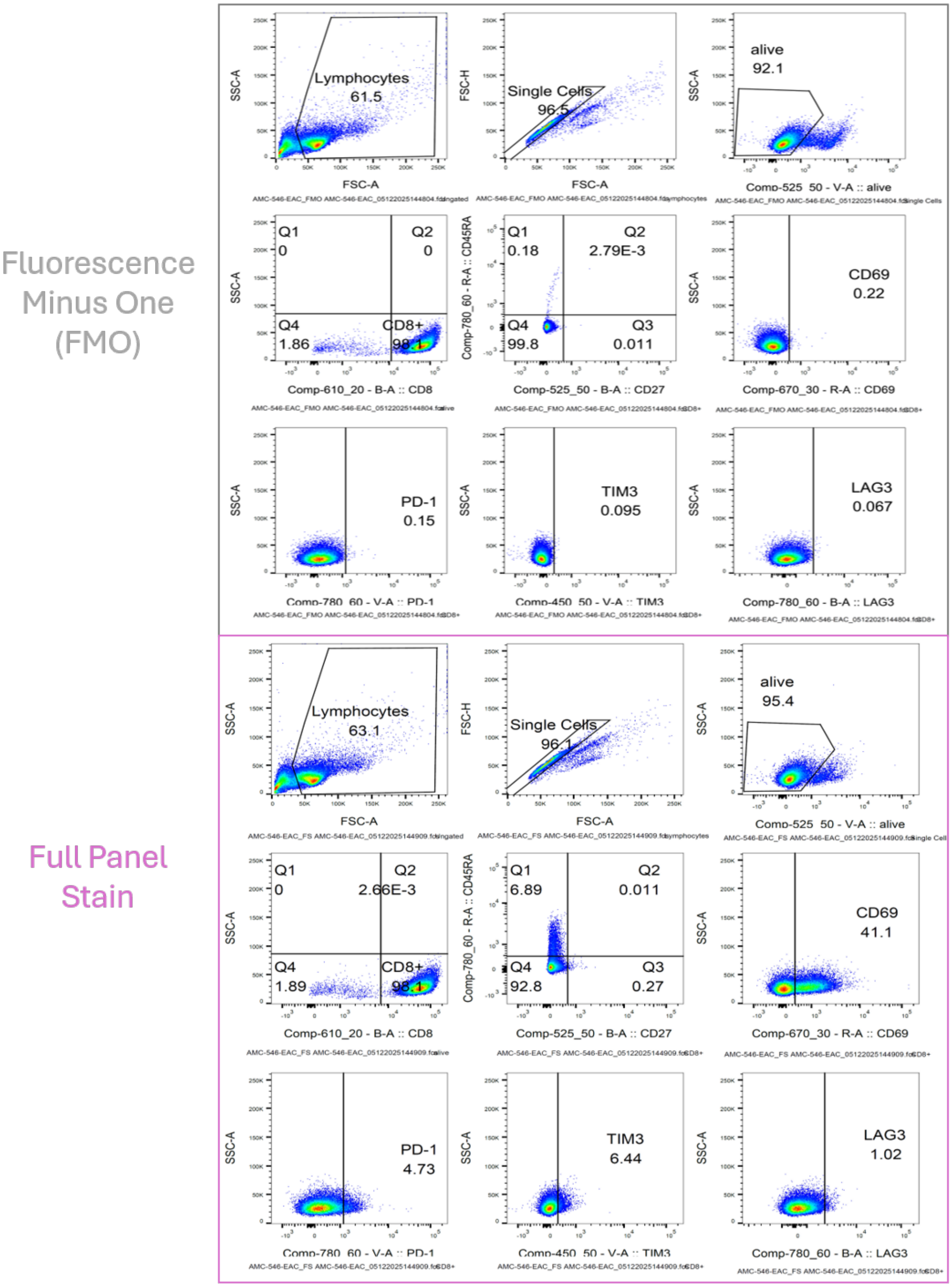


**Additional Data 12:** Gating strategy for freshly isolated tumor infiltrating T cells. Lymphocytes gated on scatter profile were subjected to doublet discrimination, then live cells were identified using eFluor negative signal. CD8 positive cells were selected for the expression of activation and exhaustion markers based on the signal from respective fluorescence minus one (FMO) tube. Overlay of this data is shown in Extended Data Fig. 5B.

### Supplementary Tables

Table legends

Supplementary table1: Clinco-pathological information of the patients who provided material for the organoids development.

Supplementary Table 2: Number of cells for scRNA seq after sorted by FACS and used for downstream data analysis after quality control (QC).

Supplementary table 3: Gene list for chromosome maintenance- R-HSA-73886.

Supplementary table 4: Gene list for DNA damage response associated genes R-HSA-73894.

Supplementary table 5: Gene list for mitotic spindle checkpoint components R-HSA-141405.6.

Supplementary table 6: Gene list for Fanconi Anemia pathway R-HSA-6783310.

Supplementary table7: Gene list for glycolysis associated genes R-HSA-70326.

Supplementary table 8: Gene list for Oxidative respiration R-HSA-1428517.

Supplementary table 9: Gene list for Fatty acid metabolism R-HSA-8978868.

Supplementary table 10: Oligo-primer sequence list.

Supplementary table 11: Gene list for glutamate receptors and ion channels.

Supplementary table 12: Gene list table for Amino-acyl tRNA synthetases.

Supplementary table 13: Gene list for MHCI reactome R-HSA-983169.

Supplementary table 14: Gene list for Interferon signaling pathway R-HSA-913531.

Supplementary table 15: Ratio of features from co-culture experiment-long term live cell imaging: timepoints; micronuclei vs non-micronuclei; cell death; interaction time.

Supplementary table 16: list of select reagents.

Supplementary table 17: Antibody information.

Supplementary table 18: Gene list for TCR segment.

### Supplementary Methods

#### Shallow whole-genome sequencing

Genomic DNA isolated from patient-derived organoids was used for shallow whole-genome sequencing (sWGS) to assess genome-wide copy number alterations (CNAs). Library preparation and sequencing were performed according to the protocols of the Amsterdam UMC sequencing facility. Raw sequencing data were processed using the QDNAseq.snakemake pipeline available on GitHub at https://github.com/tgac-vumc/QDNAseq.snakemake. Reads were aligned to the human reference genome (hg19) using BWA, followed by duplicate marking with Picard. Copy number profiles were generated using the R package QDNAseq and segmented using CGHcall. QDNAseq divides the genome into fixed genomic bins and counts reads in each bin; these counts are corrected for technical biases such as GC content and mappability, and the resulting profile is centered around the copy-number-neutral baseline for each sample. Thus, a log2 ratio of 0 represents the normalized neutral baseline, whereas positive and negative values indicate relative copy-number gain and loss, respectively. Genome-wide copy number alteration profiles were subsequently used to evaluate chromosomal instability in organoid cultures.

#### Single cell VASA sequencing

##### Coding RNA analysis

The raw FASTAQ files from the three EC patients’ samples were aligned against the reference genome (Homo sapiens, Hg 38) using the Spliced Transcripts Alignment to a Reference (STAR) aligner (v2.7.10)[1]. The cells were corrected by Unique Molecular Identifier (UMI) and being aligned with Cell Barcode (CB) were included for further analysis. Count tables (cell x gene) with expression values were formed through HTseq (v2.0.0). Data from five total plates were batch corrected and normalized, and processed using the Seurat package (v4.4.0)[2] in R. Quality control measures were applied to include qualitied cells, identified by mitochondria ratios lower than 10%, gene counts between 800 to 15,000 as well as gene reads below 200,000. After QC, 717 micronuclei cells and 696 non-micronuclei cells were used for downstream analyses in this study. Standard Seurat procedures were employed, including log-normalization, scaling and cell cycle scoring. Differential gene expression analysis was conducted using the Linear Models for Microarray Data (limma) package where empirical Bayesian methods are used as standardized (v.3.54.2)[3], with adjusted p values calculated using the Benjamini-Hochberg (BH) procedure. Module scores were calculated using the ‘AddModuleScore’ function in the Seurat package. Pathway-correlated genes were binned based on their averaged expression and subtracted from the aggregated expression of randomly selected genes from each bin. Wilcoxon signed-rank tests, adjusted for multiple comparisons using Bonferroni correction, were conducted within each group to calculate the significance of module scores and gene expression levels. Gene set enrichment analyses for gene ontology were performed using web based ShinyGo version 0.77[4]. Volcano plots were created using VolcaNoseR , a web app for creating, exploring, labeling and sharing volcano plots[5].

#### Copy number variation inference

Copy number variations (CNVs) were inferred from single-cell RNA-seq data using inferCNV (v1.18.1)[6]. For each plate, raw count matrices (genes x cells) were provided alongside cell annotation files designating each cell as either "non-MN" (NT_Control; cells without micronuclei) or "MN" (PT_Lagging; cells with micronuclei). Non-MN cells were used as the reference group. Gene genomic positions were provided using the GENCODE v27 annotation file for GRCh38. InferCNV was run with the following parameters: expression cutoff of 0.1 (recommended for single-cell data), HMM-based CNV calling enabled (HMM_type = "i6", six copy-number states), analysis mode set to "cells" to obtain single-cell resolution CNV calls, clustering by group enabled, denoising enabled, and 16 parallel threads. The HMM i6 model assigns one of six copy-number states to each genomic region per cell: state 1 (homozygous deletion), state 2 (loss), state 3 (neutral diploid), state 4 (gain), state 5 (amplification), and state 6 (high amplification). States 1-2 were classified as "Loss" and states 4-6 as "Gain" for downstream analysis. P-values were adjusted for multiple testing using the Benjamini-Hochberg (BH) false discovery rate method, applied separately for gains and losses. Chromosomal CNV enrichment was considered statistically significant at an adjusted p-value threshold of 0.05. Other specific packages used data.table (v1.18.4), dplyr (v1.2.1), ggpubr (v0.6.3). Odds ratios from Fisher's exact test were log2-transformed for visualization.

#### Non-coding RNA analysis

The cells being corrected by UMI and being aligned with CB were included for further analysis. Tables which were cells with their cDNA expression levels and possible poly(A) sequences from the reverse strand were formed through umitools (v1.1.6). The quality control (QC) procedures are as follows. Adapter sequences and the remaining poly(A) tails were trimmed separately by Trimgalore[7] and cutadapt[8]. The adapter content being successfully trimmed was verified through FastQC [9]. Lastly, SortMeRNA was implemented for In silico ribosomal RNA (rRNA) depletion [10]. The reads passing QC were demultiplexed by CB using the customized python script shown in the Code availability. MN and non-MN cells were grouped by MN (denoted as ’lagging’ in the scripts) and control, per well plate. For miRNA analysis, the reads from the same patient were pooled together and shuffled randomly via seqtk to three FASTQ files with the same size [11]. miRMaster 2.0 was used for existing and prediction of novel miRNA [12]. While miRMaster 2.0 is primarily designed for miRNA detection, it also identifies other ncRNA types such as circRNA. Though the input reads had already been pre-processed, the RA5 3’adapter (Fig. 1) was provided to allow the program to run. Input FASTQ files were labeled as CIN or control, enabling built-in DE analysis and significance testing within the software. Finally, the precursor structures of the potential novel miRNAs detected in the data were visualized using forna [13].

##### *lncRNA*

The tables which were cells with their cDNA expression levels and possible poly(A) sequences as described previously were included for further analysis. Individual cell alignment files for transcript were assembled through running StringTie2[14] by referred to the hg38 gene transfer format (GTF) file[15] ]. Further, a transcript quantification file per cell which has a cell-specific GTFs was produced via the above procedures. All the cell-specific GTFs were subsequently merged into a unified, dataset-specific reference GTF. Assembled transcripts were then classified as known or novel using GffCompare[16], which was generated by the comparison between the reference GTF with the merged GTF. Following a strategy analogous to that of Salmen et al. in their VASA-seq analysis [17], the established lncRNA criteria, includes minimum length, exon number, and class codes, is used to retain the transcripts meeting the criteria. An expression matrix of fragments per kilobase of transcript per million mapped reads (FPKM) was constructed from the per-cell transcript quantification files generated by StringTie2. To normalize expression values, FPKM values were log-transformed using the natural logarithm, log (FPKM + 1). Differential expression (DE) analysis per lncRNA was then performed by classifying cells into MN and non-MN (control) groups, applying a Wilcoxon rank-sum test[18] followed by Benjamini–Hochberg correction[19], generating the fold change and average expression. Ensembl BioMart was used to annotate the known lncRNAs[15]. The GffCompare classification file was used to annotate the novel transcripts. Lastly, the final lncRNA DE results were established through 1) merging the known lncRNAs and novel transcripts with DE results from the previous precesses; 2) filtering out unknown non-coding genes. The ones classified as fully assembled transcripts by GffCompare were then annotated as the final novel predicted lncRNAs.

##### *Network analysis*

To address the cellular network potentially involving ncRNAs, the selection steps showing as follows are performed. miRNAs with p-values lower than 0.05; lncRNAs with adjusted p-values lower than 0.05; lncRNAs with p-values lower than 0.005; coding RNAs with logFC lower than 0.18 and adjusted p-values lower than 0.05 were included for proceeding network analysis. Further, the prediction table of miRNAs binding coding RNAs was created by running miRTarBase[20]; the one of lncRNAs was proceeded by performing ENCORI[21]. The known miRNA-lncRNA interactions analysis were investigated with DIANATools[22]. The list of genes corresponding to the coding RNAs found to be potentially interacting with the ncRNAs was cross-referenced with the list of differentiated expressed coding RNAs to obtain an overview table of the genes potentially interrupted by the ncRNAs. The downregulated genes in the table was used as input for processing an IPA network and pathway analysis[23].

##### *Chromosomal localization of significant ncRNAs*

To visualize the genomic distribution of ncRNAs that were significantly differentially expressed between the Lagging and Control groups (adj.P.Val $< 0.1$), an ideogram of the human genome (GRCh38 assembly) was generated using the karyoploteR package (v1.28.0) in R. The chromosomal location of each gene (chromosome, start and end positions) was obtained from the corresponding column in the limma results table (annotated using EnsDb.Hsapiens.v86 for genes where this information was not directly available) and represented as a GRanges object (GenomicRanges package). Each gene was represented by a marker at its chromosomal position (using the kpPlotMarkers function), coloured according to the direction of the change in expression: red for genes overexpressed in Lagging (logFC $> 0$) and blue for underexpressed genes (logFC $< 0$), accompanied by the name of the corresponding gene.

##### *ncRNA expression heatmap (MN vs non-MN)*

Based on the list of lncRNAs and miRNAs that were significantly differentially expressed between the lagging (MN) and control (non-MN) conditions (limma analysis scRNAseq, adj. P-value $< 0.1$), an expression heatmap was generated using the normalised data (SCT, Seurat v5) from the Seurat object that integrates the three patient samples (Pt #1, Pt #2, Pt #3). For each significant gene, a single-cell-level version was generated, in which each column represents a single cell rather than a group average, while still centering each gene's expression on the mean expression across pooled Control cells and visually grouped by Patient and Condition. In addition, expression heatmaps were generated for four sets of genes selected a priori on the basis of their biological relevance: three sets related to lipid and energy metabolism (metab_down1: $n = 12$ genes, including enzymes involved in fatty acid synthesis and β-oxidation; metab_down2: $n = 10$ genes related to mitochondrial metabolism/transport; metab_down3: $n = 9$ genes from the glycolytic pathway and the nuclear pore complex) and a set of glutamate receptors and transporters (glutamate: $n = 34$ genes, including ionotropic AMPA/kainate/NMDA receptors, metabotropic receptors and SLC1/SLC7 transporters). For each gene set, single-cell expression heatmaps were generated using normalised data from the SCT assay (Seurat v5). In these heatmaps, each patient was centred relative to their own control (rowMeans() of the Control cells/samples from that same patient), in order to eliminate baseline variability between patients and better isolate the specific effect of the Lagging condition within each individual. The colour scale (blue–white–red, representing Log2FC) was adjusted according to the actual magnitude of the observed changes, in order to optimise visual contrast and avoid signal saturation or flattening when expression changes were of smaller magnitude. Hierarchical clustering of rows (genes) was performed using ComplexHeatmap(v.1.18.1),, with the default parameters (Euclidean distance, complete linkage). Column annotations were added indicating the Patient and Condition, as well as the proportion of cells in each phase of the cell cycle (G1/S/G2M, inferred by Seurat::CellCycleScoring) within each group, represented as a stacked bar chart. Using `column_split`, allowing the visualisation of expression heterogeneity within each group.

#### RNA interference for knockdown

OE-33, FLO-1 and KYAE-1 were seeded on 24-wells and ibidi 8-well chambers under 60% cell density one day before gene perturbance. RNAiMAX (Invitrogen, #13778150), siRNA control and siPURPL were used according to the manufacturer’s protocol in presence or absence of 0.5 µM MPS1i. After 48h of transfection, a part of washed cells was collected for RNA extraction in Trizol and other for micronucleated cell counting using confocal microscope.

#### Confocal imaging

Cells were seeded in ibidi 8-well chambers at 60% confluency a day prior to the treatment for CIN induction, PURPL knockdown or metabolic perturbations. the At the end of the treatment duration, cells were fixed using 4% paraformaldehyde for 10 minutes and washed twice using PBS, following nucleus staining using DAPI (Sigma, #MBD0015). Imaging chambers were imaged using Leica confocal microscopy (Leica SP8 AOBS with a DMi8 system). The nuclear signal was observed by exciting with a 405 nm argon laser (laser intensity: 5-10%) and detected with a spectral PMT (range: 420 nm – 500 nm, gain: 275-500). Brightfield images were obtained using the transmission PMT detector (gain:275-500). Images were processed using Metlab software.

#### Drug treatment

##### CIN induction using MPS1 inhibitor

OE-33, FLO-1 and KYAE-1 were seeded on 24-wells and ibidi 8-well chambers under 60% cell density one day before treatment. The cells were treated with 0.5 µM MPS1i (Reversine, Med Chem Express #HY-14711) or dmso for 72 hours, at which they were washed with PBS and fixed using 4% PFA for confocal microscopy or collected in Trizol (Invitrogen, # 15596-026) for RNA extraction using RNeasy mini kit (Qiagen, #74106).

#### Metabolic perturbations:

##### *RT-PCR:*

For metabolic gene expression related RT-PCR, cells were treated either with 100µM metformin (Med Chem Express, #HY-B0627); or 10µM DL-AP4 (Med Chem Express #HY-100743); 10µM L-glutamate (Abcam, #ab120049) in combination with reversine or dmso for 72 hours. Cells were trypsinized, and washed with PBS, followed by cell pellet resuspesion in Trizol. RBA extraction was performed using Qiagen RNeasy kit (Qiagen, # 74106). In a given experiment, equal amount of RNA per sample was converted to cDNA using MLV-RT kit (Invitrogen, # 28025013) and random hexamers (Life Technologies, # N8080127). Primer sequence for the target genes, endogenous controls and the small interring RNA for PURPL and control is available in Supplementary Table 10.

##### *Seahorse XFe96 Extracellular flux analysis*

The Seahorse XFe96 Extracellular Flux Analyzer (Agilent) was used to measure the oxygen consumption rate (OCR) and extracellular acidification rate (ECAR) of the patient-derived organoid line and EAC cell lines. Organoids were dissociated and seeded at 1.5 x 104 cells/well in poly-D-lysine-coated XFe96 cell culture microplates (Agilent, # 103794-100) from Mito stress test (Agilent, # 103015-100). Cells were treated with either 1mM Metformin (Sigma, # PHR1084-500MG), or an equivalent volume of DMSO for 16 h prior to the assay. One hour before the assay, culture medium was replaced with Seahorse XF DMEM assay medium (pH 7.4, Agilent) supplemented with 25 mM glucose, 1 mM pyruvate, and 2 mM glutamine, and cells were equilibrated at 37°C in a non-$CO_2$ incubator. OCR and ECAR were measured using the Mito Stress Test protocol (Agilent), in which oligomycin (2.0 µM), FCCP (1.5 µM), and a combined rotenone/antimycin A solution (0.1 µM / 1.0 µM) were sequentially injected according to the manufacturer's instructions. Values were normalized to protein content per well, determined by BCA assay (ThermoFisher, # 23225). For induced CIN EAC cell lines were used at 7500 cells each well of 96 well plate a day before treatment with 1 µM MPS1i. Cells were then subjected to Seahorse assay 24h after the MPS1i treatment. Basal measurements were used for plotting oxygen consumption rate (OCR) and extracellular acidification rate (EACR) shown in figure 2. Reagent information is available in supplementary table 16.

#### Flow cytometry:

##### *Puromycin staining:*

Cells were seeded at 100,000 cells per well in 12-well plates and treated with 0.5 µM reversine or vehicle control for 72 h to induce chromosomal instability (CIN). Cells were then harvested and transferred to a round-bottom 96-well plate at a total volume of 100 µl per well. Puromycin (Merck, #P7255) was added to a final concentration of 10 µg/ml, and cells were incubated for 60 min at 37°. After puromycin pulse, cells were washed twice in ice-cold FACS buffer and stained with a fixable viability dye (FVD780, 1:10,000) in PBS for 15 min at 4°C in the dark. Cells were then washed, fixed and permeabilized using the eBioscience™ Foxp3 / Transcription Factor Staining Buffer Set (Thermo Fisher Scientific, #00-5523-00) according to the manufacturer's protocol (20 min, room temperature), and afterwards washed twice in 1× Permeabilization Buffer. Non-specific binding was blocked using intracellular blocking buffer (1× Permeabilization Buffer with 20% FCS) for 10 min at room temperature. For each cell line, samples were split into four conditions: vehicle-treated unstained control, vehicle-treated anti-puromycin stained, reversine-treated unstained control, and reversine-treated anti-puromycin stained (30% of cells for unstained controls, 70% for stained conditions). Stained samples were incubated with anti-puromycin antibody (clone 12D10, Alexa Fluor™ 647 conjugate; Merck, #MABE343-AF647; 1:125) for 1 h at 4°C without an intervening wash step, followed by two washes in Permeabilization Buffer. Cells were resuspended in FACS buffer and acquired on a BD Fortessa flow cytometer using FACS Diva software.

##### *MHC class I expression:*

MPS1 inhibitor or equivalent dmso treated OE-33, FLO-1 and KYAE-1 were collected into FACS tubes. The cells were then stained by APC anti-human HLA-A,B,C Antibody (Biolegend, #311409) in dark at room temperature for 15 minutes. The fluorescent signals from the stained cells are running via BD FACSMelody.. For patient derived EAC lines, anti-human HLA-ABC, clone W6/32, mouse IgG2a, PE-conjugated (Invitrogen / Thermo Fisher, # MA1-19662) was used at 1:50 concentration for 30 min at 4 C in the dark, cells were washed twice in PBS and data was acquired on flow cytometer. Flow data analysis is done through FlowJo version 5.4 and beyond and gating strategy is provided in supplementary figures wherever possible.

##### *Flow cytometric characterization of expanded TILs*

Expanded TILs and CD8 enriched T cells were phenotypically characterized by multicolor flow cytometry. Briefly, approximately $1 \times 10^5$ cells were stained with a viability dye followed by fluorochrome-conjugated antibodies against CD45, CD3, CD4, CD8, CD25, CD27, CD39, CD45RA, CD57, CD103, CD127, and PD-1. Samples were acquired on a flow cytometer and analyzed using FlowJo version 5 and beyond (Extended Data Fig. 5b, supplementary figure 11). Antibody information is available in supplementary table 17.

#### Differential gene expression analysis from co-culture

The raw FASTAQ files from the $2^{nd}$ EC patients’ CD8 TILs, MN and non-MN cells after CD8 TIL engagement were processed following the same procedures in the method section “Coding RNA analysis”. Number of photoactivated cells at the time of FACS sort is given in supplementary table 2. After QC, 119 CD8 TILs interacted with MN cells, 84 CD8 TILs interacted with non-MN cells, 69 MN cells and 133 non-MN cells were used for downstream analyses in this study. Differential gene expression analysis was performed using the same methods described under “Coding RNA analysis” section.

#### TCR segment analysis

The TCR gene expression quantification of CD8 TILs passing QC were processed as follows. A curated reference panel of 108 human TCR gene segments was compiled from IMGT database annotations cross-referenced with Ensembl release 109, stored in a tab-delimited file (TCRreceptors.txt; columns: Ensembl ID, HGNC symbol, chain). The panel covers four TCR chains: TRA (alpha chain): 50 segments ( 41 variable (TRAV1-1 to TRAV41), 8 joining (TRAJ1–TRAJ8), and 1 constant (TRAC)), TRB (beta chain): 52 segments (38 variable (TRBV2 to TRBV30), 13 joining (TRBJ1-1 to TRBJ2-7), and 2 constant (TRBC1, TRBC2), TRG (gamma chain): 2 segments (2 constant (TRGC1, TRGC2)), and TRD (delta chain): 1 segment (1 constant (TRDC)) TRD is excluded from this figure as only 1 segment was present in the reference and none were consistently detected across groups (supplementary table 18). Gene identifiers in the count matrices were matched against HGNC symbols in the reference by exact string matching (avoiding partial matches on hyphenated names such as TRAV38-2DV8). For each biological group, raw counts were summed across all cells within the group. A TCR segment was classified as detected if its summed count exceeded zero , that is, at least one read mapping to that locus was observed across the pooled cells of the group. No normalization threshold was applied; detection is binary (present/absent at the group level). Three groups of CD8 TILs were compared based on their interaction history, identified by photo tagging: 1) None: CD8 TILs with no interaction partner (pure sorted T cells; 2) MN-T: Photo-tagged CD8 TILs that physically interacted with MN ; 3) and non-MN-T: Photo-tagged CD8 TILs that physically interacted with non-MN cells.

#### Visualisation and software

All analyses were performed in R version 4.3.3. Key packages: dplyr and tidyr (data manipulation), ggplot2 (visualisation), vegan (Shannon diversity), stringr (pattern matching), ggrepel (label repulsion), ggpubr (significance annotations), and conflicted (namespace conflict resolution). Figures were exported as SVG, PDF and TIFF (300 dpi, LZW compression). TCR gene segment annotations were obtained from the IMGT database (www.imgt.org) and Ensembl release 109.

btz931 [pii]

10.1093/bioinformatics/btz931

5 Goedhart, J. & Luijsterburg, M. S. VolcaNoseR is a web app for creating, exploring, labeling and sharing volcano plots. *Sci Rep* **10**, 20560 (2020). https://doi.org/10.1038/s41598-020-76603-3 [pii]

76603 [pii]

10.1038/s41598-020-76603-3

6 Tickle, T., Tirosh, I., Georgescu, C., Brown, M. & Haas, B. inferCNV of the Trinity CTAT Project. *Klarman Cell Observatory, Broad Institute of MIT and Harvard* (2019).

7 Krueger, F. *et al.* FelixKrueger/TrimGalore: v0. 6.10-add default decompression path. *Zenodo* (2023).

8 Martin, M. Cutadapt removes adapter sequences from high-throughput sequencing reads. *EMBnet. journal* **17**, 10-12 (2011).

9 Bittencourt, S. A. FastQC: A quality control tool for high throughput sequence data. *Babraham Bioinformatics* (2010).

10 Kopylova, E., Noe, L. & Touzet, H. SortMeRNA: fast and accurate filtering of ribosomal RNAs in metatranscriptomic data. *Bioinformatics* **28**, 3211-3217 (2012). https://doi.org/bts611 [pii]

10.1093/bioinformatics/bts611

11 Li, H. seqtk Toolkit for processing sequences in FASTA/Q formats. *GitHub* **767**, 69 (2012).

12 Fehlmann, T. *et al.* miRMaster 2.0: multi-species non-coding RNA sequencing analyses at scale. *Nucleic acids research* **49**, W397-W408 (2021).

13 Kerpedjiev, P., Hammer, S. & Hofacker, I. L. Forna (force-directed RNA): Simple and effective online RNA secondary structure diagrams. *Bioinformatics* **31**, 3377-3379 (2015). https://doi.org/btv372 [pii]

10.1093/bioinformatics/btv372

14 Kovaka, S. *et al.* Transcriptome assembly from long-read RNA-seq alignments with StringTie2. *Genome Biol* **20**, 278 (2019). https://doi.org/10.1186/s13059-019-1910-1 [pii]

1910 [pii]

10.1186/s13059-019-1910-1

15 Harrison, P. W. *et al.* Ensembl 2024. *Nucleic Acids Res* **52**, D891-D899 (2024). https://doi.org/7416379 [pii]

gkad1049 [pii]

10.1093/nar/gkad1049

16 Pertea, G. & Pertea, M. GFF Utilities: GffRead and GffCompare. *F1000Res* **9** (2020). https://doi.org/ISCB Comm J-304 [pii]

10.12688/f1000research.23297.2

17 Salmen, F. *et al.* High-throughput total RNA sequencing in single cells using VASA-seq. *Nat Biotechnol* **40**, 1780-1793 (2022). https://doi.org/10.1038/s41587-022-01361-8 [pii]

1361 [pii]

10.1038/s41587-022-01361-8

18 Wilcoxon, F. Individual comparisons of grouped data by ranking methods. *J Econ Entomol* **39**, 269 (1946). https://doi.org/10.1093/jee/39.2.269

19 Benjamini, Y. & Hochberg, Y. Controlling the false discovery rate: a practical and powerful approach to multiple testing. *Journal of the Royal statistical society: series B (Methodological)* **57**, 289-300 (1995).

20 Cui, S. *et al.* miRTarBase 2025: updates to the collection of experimentally validated microRNA-target interactions. *Nucleic Acids Res* **53**, D147-D156 (2025). https://doi.org/7907368 [pii]

gkae1072 [pii]

10.1093/nar/gkae1072

21 Li, J.-H., Liu, S., Zhou, H., Qu, L.-H. & Yang, J.-H. starBase v2. 0: decoding miRNA-ceRNA, miRNA-ncRNA and protein–RNA interaction networks from large-scale CLIP-Seq data. *Nucleic acids research* **42**, D92-D97 (2014).

22 Vlachos, I. S. & Hatzigeorgiou, A. G. Functional Analysis of miRNAs Using the DIANA Tools Online Suite. *Methods Mol Biol* **1517**, 25-50 (2017). https://doi.org/10.1007/978-1-4939-6563-2_2

23 Kramer, A., Green, J., Pollard, J., Jr. & Tugendreich, S. Causal analysis approaches in Ingenuity Pathway Analysis. *Bioinformatics* **30**, 523-530 (2014). https://doi.org/btt703 [pii]

10.1093/bioinformatics/btt703
